# OptoTrain: an incubator-resident illuminator for chronic optogenetic stimulation of cell cultures, with 24 independently programmable channels

**DOI:** 10.64898/2026.12.18.775277

**Authors:** Júlia Tárnoki-Zách, Miklós Csiszér, Eszter Geiszelhardt, Maissa Ben Mahmoud, Katalin Schlett, Attila Szűcs, Krisztián Tárnok, András Czirók

## Abstract

**Objective:** Chronic optogenetic stimulation of cultured cells over days to weeks requires illumination inside a standard culture incubator, reliable delivery of light pulses of defined amplitude and duration to each well, and a characterized optical and thermal operating range suitable for the cultured cells.

**Approach:** We developed BPC OptoTrain, an enclosed 24-well LED illumination unit that resides in a humidified incubator and is connected to an external touchscreen controller. Five 470 nm LEDs illuminate each well; a regulated current sets the amplitude in 63 steps without pulse-width modulation. Optical stimulus patterns are stored in the illumination unit and time each well independently with 1 ms resolution. We measured irradiance, its spatial distribution, crosstalk across channels, pulse timing and culture-liquid temperature, and reconstructed the irradiance at the culture plane with a radiation model fitted to spatial maps and angular profiles.

**Main results:** Estimated culture-plane irradiance reached approximately 600 µW/mm^2^ at the well centre and exceeded 85% of the central value over a 12.6 mm diameter. Spatially averaged well outputs varied by 3.90%, and crosstalk between adjacent wells was below 0.1%. Light pulses were rectangular with 16 µs transitions, and pulse widths of 1–20 ms showed pulse-to-pulse standard deviations below 5 µs in single-channel operation. A chronic protocol with a 3% duty cycle in all wells raised the culture-liquid temperature by 0.24 °C, and a thermal model gives duty-cycle limits of 17.6% and 5.5% for a 2 °C rise at approximately 180 and 500 µW/mm^2^. Under microscope-based 470 nm illumination, ChR2-H134R-expressing hippocampal neurons exhibited photocurrents within the OptoTrain irradiance range and reliable burst firing near the upper limit of that range.

**Significance:** OptoTrain enables independently programmed chronic stimulation of 24-well cultures with defined light pulses inside a standard incubator, so that temporal patterns can be compared at matched irradiance and dose, and staggered cultures can be trained in parallel.

## 1 Introduction

Optogenetics makes it possible to impose defined patterns of neuronal activation with a temporal specificity that is difficult to achieve by chemical stimulation alone [Boyden et al., 2005, Yizhar et al., 2011, Emiliani et al., 2022]. Several research questions concern the cumulative effect of stimulation sustained over hours or days rather than the response within a short recording session. Examples include activity-dependent maturation of stem-cell-derived neurons [Pagan-Diaz et al., 2020] and the training of cultured networks to anticipate temporal intervals [Goel and Buonomano, 2016]. Neurons also adjust to their own imposed activity: 24 h of photostimulation at 3 Hz roughly halves the excitatory synaptic currents of ChR2-expressing neurons in organotypic slices [Goold and Nicoll, 2010], and long-term photostimulation moves the axon initial segment away from the soma [Grubb and Burrone, 2010]. The effects extend beyond neurons: neuronal activity promotes oligodendrocyte differentiation and myelination [Lee et al., 2016] and the proliferation of glioma cells through secreted neuroligin-3 [Venkatesh et al., 2015]. Chronic optical pacing is also used outside the nervous system, to mature engineered cardiac tissue derived from human induced pluripotent stem cells [Dwenger et al., 2021] and to train skeletal-muscle bioactuators [Raman et al., 2016].

The temporal structure of stimulation can itself be an experimental variable: burst-patterned photostimulation relocated the axon initial segment, whereas regular stimulation at the same frequency did not [Grubb and Burrone, 2010]. Additionally, in stem-cell-derived mouse and human neurons, 48 h of oscillatory and Poisson-distributed stimulation with the same number of light pulses affected maturation differently [Ben Mahmoud et al., 2026]. Comparisons of rhythmic and stochastic paradigms likewise require optical amplitude to remain independent of the pulse schedule so that cumulative optical dose can be matched between conditions. This makes the shape of each light pulse matter on the millisecond scale. Many programmable multiwell illuminators dim their LEDs by pulse-width modulation (PWM): the LED current is switched between zero and a fixed value, and intensity is set by the fraction of each modulation period during which it is on. The PWM period of the 12-bit LED drivers used in the open designs compared below is approximately 1 ms, comparable to the millisecond light pulses used to evoke action potentials. At a reduced setting, a 1 ms pulse is therefore delivered as a single shorter flash at full LED current and a longer pulse as a train of such flashes. How closely the photocurrent follows this modulation depends on the opsin and temperature. ChR2-H134R closes slowly relative to a 1 ms PWM period [Lin et al., 2009]. For the faster channelrhodopsin Chronos [Klapoetke et al., 2014], the deactivation time constant was 0.76 ms at 36 °C in HEK-293T cells. Even for Chronos, however, the measured photocurrent cutoff frequency at this temperature was 150 Hz [Keppeler et al., 2018], well below the approximately 1 kHz PWM frequency. Where the photocurrent approaches saturation, a brief flash at full current is not equivalent to a longer exposure at proportionally lower irradiance. Under PWM, intensity and pulse timing are thus entangled in the regime of single-spike stimulation. When amplitude is set by a regulated LED current instead, irradiance is constant throughout a pulse and pulse width is set by the schedule alone.

Experiments employing chronic light stimulation require devices that operate under, or actively maintain, tissue culture conditions and illuminate multiple independent cultures with programmable temporal patterns. We developed BPC OptoTrain (BioPhys-Concepts Ltd), hereafter OptoTrain, to meet these requirements without PWM. Its enclosed illumination unit holds a 24-well plate inside a humidified incubator and illuminates each well with five 470 nm LEDs, whose amplitude is set by a regulated current. Every well follows its own pulse schedule with 1 ms resolution, and stored protocols run from the illumination unit’s own memory. We compared OptoTrain with published research instruments and commercial systems that can apply independently programmed conditions across a multiwell plate (Table 1) along four axes: the emitters used, how intensity and pulse timing are generated, whether the device resides in an incubator or provides its own culture environment, and whether a stored protocol runs without a computer.

**Table 1:**
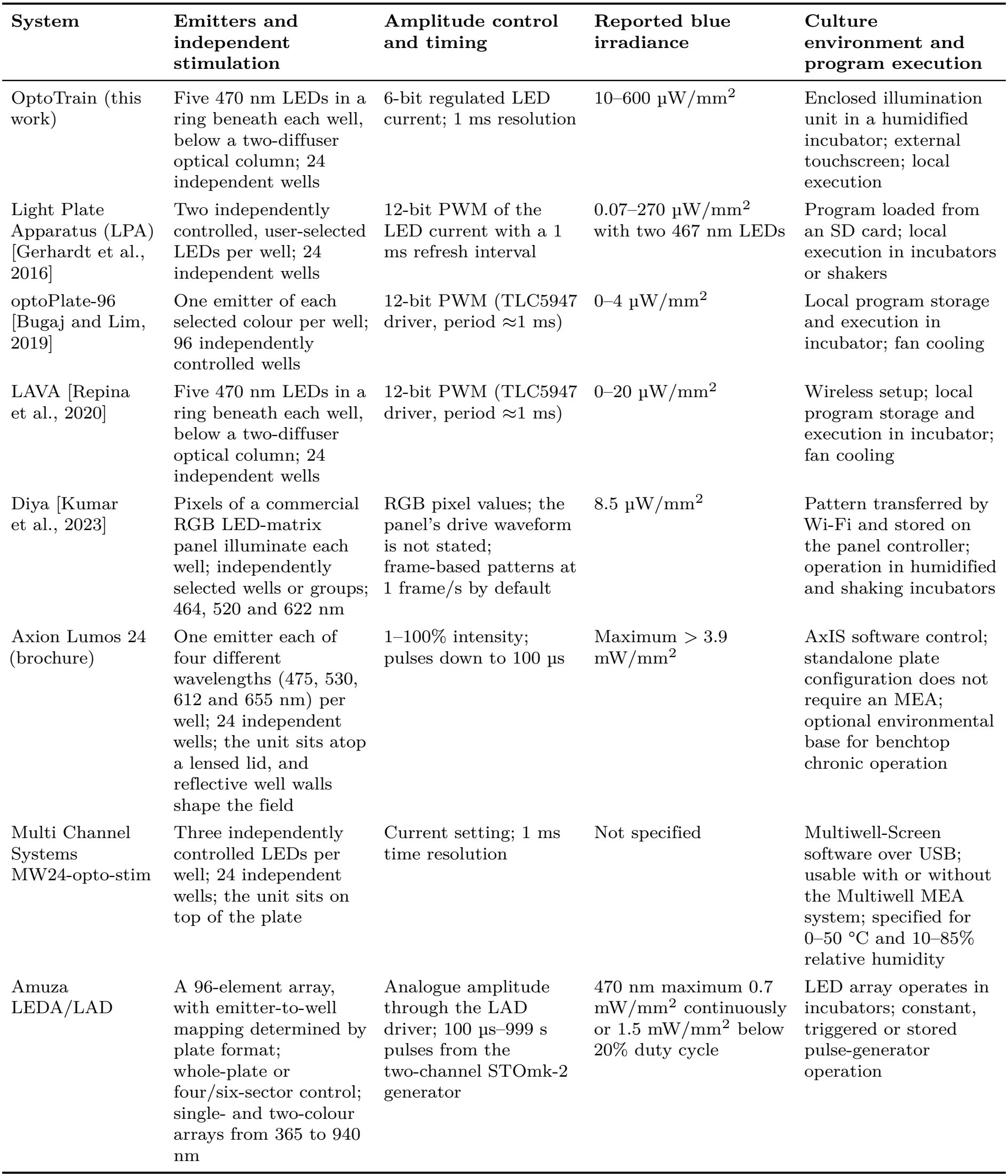
Comparison of programmable multiwell illumination systems. Values describe the cited implementation or current vendor specification rather than every possible LED configuration. Entries refer to the 24-well format where a system supports several; otherwise the plate format is stated in the second column. Irradiance values are approximate. PWM periods of the TLC5947 driver follow from its 12-bit counter and 2.4–5.6 MHz internal oscillator (datasheet). *Local execution* means that a stored experiment can run without a data connection to a computer; power connections may remain. Reported irradiances are indicative, as measurement planes, detectors, wavelengths and plate geometries differ among systems. Vendor specifications were accessed on 11 October 2026.

Most systems place one emitter of each available wavelength per well (Table 1). optoPlate-96 and the Axion Lumos do so for one and four wavelengths respectively, and the Light Plate Apparatus (LPA) uses two user-selected LEDs. The Multi Channel Systems MW24-opto-stim uses three LED positions per well, and Diya uses several pixels of an RGB matrix. Only LAVA, like OptoTrain, illuminates each well with five 470 nm LEDs. The open designs, LPA, optoPlate-96 and LAVA, set intensity by 12-bit PWM with an approximately 1 ms period, and LAVA reports that pulse accuracy and precision decrease below 10 ms. Diya updates frame-based patterns once per second by default. The Amuza LED arrays are amplitude-controlled, but a two-channel pulse generator drives them as a whole plate or in four or six sectors. Lumos and the MW24-opto-stim control every well independently with sub-millisecond or millisecond timing, but their specifications do not state how amplitude is generated. The open designs, Diya and the Amuza arrays operate inside a standard culture incubator. Lumos and the MW24-opto-stim were developed alongside multiwell microelectrode-array recording systems and neither is specified for a humidified incubator. Lumos is instead offered with an environmental base that regulates temperature, CO_2_ and humidity for benchtop work, and the MW24-opto-stim is specified for 10–85% relative humidity. The open designs and Diya store the program on an onboard microcontroller or computer and run without a data connection, whereas Lumos and the MW24-opto-stim are controlled from vendor software on a computer. OptoTrain combines several emitters per well, regulated-current amplitude, independent millisecond schedules in every well and local execution in a humidified incubator.

In the following, we describe the design of OptoTrain and characterize the quantities needed to interpret a chronic stimulation experiment: the dependence of irradiance on intensity control level, its spatial distribution within and between wells, optical crosstalk, pulse timing and unintended heating of the culture liquid. Because the culture lies about 1 mm above an extended emitting surface, readings from a raised detector cannot simply be scaled to the culture plane; we therefore estimate the irradiance profile there with a radiation model fitted jointly to spatial maps at several heights and angular profiles at several radii. Finally, as a functional test of the stimulation regime, we recorded photocurrent and firing from ChR2-expressing primary neurons during temporally patterned 470 nm illumination on an electrophysiology microscope.

## 2 System design

### 2.1 System architecture

OptoTrain comprises an incubator-resident LED illumination unit and an external controller (Fig. 1a,b). The enclosed illumination unit accepts a 24-well plate. Because plate footprints differ slightly between manufacturers, the device reported here was built for a Nunc 24-well plate (catalogue no. 142485; 19.6 mm well pitch). The illumination unit contains the emitters, current drivers and a Raspberry Pi Pico microcontroller (RP2040); the controller contains a Raspberry Pi 3B+ computer, touchscreen, power supply, USB interface and TTL trigger input. Splitting the instrument in two keeps the computer, display and power supply, with their heat and any RF emission, out of the humidified incubator, while the user interface remains accessible without opening the incubator door. The units communicate at 9600 baud by RS485 over a 2 m, 0.2 mm-thick flexible ribbon cable routed through the incubator-door seal; a wired link was chosen because wireless links do not reliably penetrate the metal incubator chassis. The same cable supplies power to the illumination unit.

**Figure 1:**
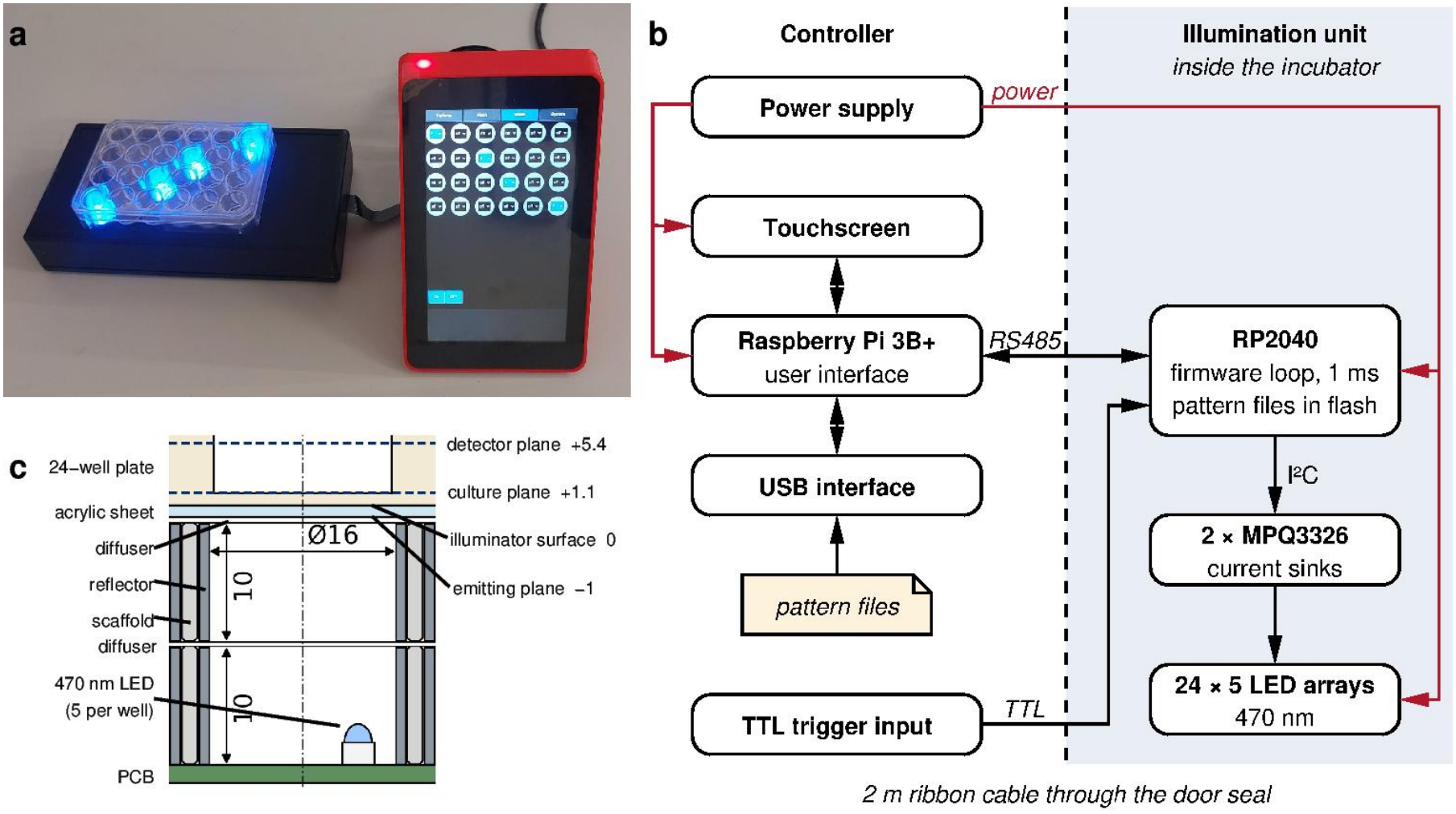
OptoTrain system design. (a) The illumination unit carrying a 24-well plate with several wells lit (left), connected by the ribbon cable to the touchscreen controller (right). (b) Block diagram. The controller, outside the incubator, comprises the power supply, touchscreen, Raspberry Pi 3B+, a USB interface for pattern files and a TTL trigger input. The illumination unit, inside the incubator, comprises the RP2040 microcontroller, which runs the 1 ms firmware loop and stores pattern files in flash, two MPQ3326 current sinks and 24 arrays of five 470 nm LEDs. The two units are linked by RS485 and the TTL line over a 2 m ribbon cable through the incubator-door seal; a single supply powers both (red lines). (c) Cross-section of the optical column of one well, through the well axis. Of the ring of five LEDs on the LED and driver board, one lies in the section plane. Above it, two 10 mm segments of nickel-plated copper tube (16 mm inner diameter), held by 3D-printed rasters, are separated by a matte diffuser foil and capped by a second, identical 0.5 mm foil, on which lies the 1 mm acrylic sheet; the 24-well plate rests on the acrylic. Heights are given in mm from the illuminator surface, the top of the acrylic: LED plane *−* 22.5, middle diffuser *−* 12, emitting plane (top diffuser) *−* 1, culture plane (well-floor top of the Nunc plate) +1.1, and the 5.4 mm detector plane of the measurements made without a plate.

The controller runs a touchscreen application that transfers and compares pattern files between USB storage and the illumination unit, assigns a stored pattern or trigger mode to each well, selects per-well static intensity levels and starts or stops a run. Temporal pattern files are stored in the illumination-unit microcontroller’s flash memory, so stimulation proceeds locally after configuration and does not require continuous communication with a host computer.

### 2.2 Illumination unit and intensity control

The 24 illumination channels are arranged on a 6 × 4 grid with 19.6 mm pitch. Each position on this grid corresponds to one well of a standard 24-well plate placed on the illuminator; we refer to these positions as wells whether or not a plate is present. Each channel comprises five series-connected Würth Elektronik 150141BS63130 blue LEDs (peak wavelength 470 nm) arranged in a ring beneath one well. Above each ring, the optical column consists of two stacked 10 mm segments of nickel-plated copper tube (16 mm inner diameter), separated by a 0.5 mm matte diffuser foil and capped by a second, identical foil, and the stack is closed by a 1 mm clear acrylic (plexiglass) sheet (Fig. 1c). Its top surface, the illuminator surface, is the reference plane for all heights given below. The optical stack follows the 24-well LAVA design [Repina et al., 2020], in which five series-connected LEDs on a circle beneath each well illuminate it through two stacked light guides, with one diffuser between them and a second on top; OptoTrain differs in its LEDs and in using reflective metal tube segments rather than 3D-printed acrylic light guides. Distributing each well’s output over five emitters, rather than one high-power emitter, broadens the field and lowers the drive current per LED. Two Monolithic Power MPQ3326 16-channel current sinks, with 12 channels of each in use, drive the 24 strings. Each channel’s LED current is set by an integer intensity level from 0 to 63: level 0 switches the channel off, and levels 1–63 select 63 constant-current steps of the driver. Each light pulse is therefore a single continuous emission whose amplitude (intensity level) and duration are set independently, rather than a train of fixed-amplitude flashes at a fixed pulse-width-modulation frequency.

Each channel draws up to 375 mW electrically at full output, corresponding to 9 W when all 24 channels are continuously illuminated. This is a design bound rather than the chronic operating condition; time-averaged loads were evaluated by the thermal protocol described in Methods.

### 2.3 Stimulation programming

A locally stored temporal pattern consists of three-byte records: one intensity-level byte followed by a big-endian 16-bit state duration in milliseconds. The minimum programmable state is 1 ms and one record can encode up to 65,535 ms; longer states are represented by consecutive records. The firmware repeats a pattern file until the channel is stopped. A separate pattern or static intensity level can be assigned to every well. In external-trigger mode, the TTL input is sampled once per pass of the firmware loop described below and gates each selected channel at its stored static intensity level.

The firmware runs a single main loop that services the RS485 link, scans the 24 channels in a fixed order and then sleeps for 1 ms. When a channel’s deadline has expired, its next record is applied by an I^2^C write to the current sink and the following deadline is set from the time of service. Because deadlines are not anchored to an absolute clock, service latencies accumulate from record to record, and transitions serviced earlier in a scan can delay later channels; both effects were quantified by the timing measurements described in Methods.

For matched-dose experiments, the duration of every nonzero state is summed before a run. Temporal patterns can therefore be constructed with equal integrated on-time at each intensity level but different temporal organization. These calculations describe the programmed dose; delivered optical timing, including the per-record overhead quantified in Results, was measured independently.

## 3 Methods

### 3.1 Light sensor and its absolute calibration

A TSL2591 light sensor was carried by an automated three-axis delta platform. Its active die (0.802 × 0.716 mm) lies beneath an approximately 1 mm entrance aperture that restricts the directions from which light reaches it. The sensor was operated at 1× gain and 300 ms integration. Before each measurement, a fresh “dark” reading was acquired at the same position with the light source turned off, and analysis below used the dark-corrected value of the light sensor’s broadband channel, *s*, in counts. The angular acceptance of the light sensor, *G*(*ψ*), was measured in a separate experiment by rotating the light sensor about two orthogonal axes through the die plane while it faced a single illuminated OptoTrain well 150 mm away. The half-power half-angle was 27.0° in one plane and 29.6° in the other, and the same measurement placed the die 2.4 mm behind the sensor face.

The light sensor was calibrated against a Gigahertz-Optik PT-9610 optical power meter with an integrating-sphere head, using an OptoTrain illuminator as the light source. Both detectors were placed in contact with the illuminator surface at the centre of a well. The reference head measures the total radiant power, *P*, entering its circular entrance port of diameter 5.0 mm and area *A*_port_ = 19.6 mm^2^; the reference irradiance is therefore

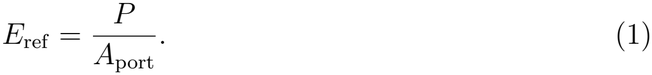

The light-sensor signal increased linearly with the reference irradiance over the measured range (*R*^2^ = 0.9997). The calibration constant, *K*, is the slope of this relation,

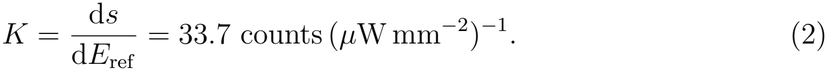

Every light-sensor reading *s* was converted to irradiance as

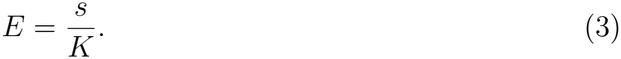

As the light sensor’s angular acceptance differs from that of a cosine receiver, *K* applies exactly in the calibration arrangement; for other geometries a radiation model is needed to evaluate readings.

### 3.2 Characterization scans

Optical characterization of the OptoTrain device used pre-programmed scans moving the TSL2591 light sensor described above. In the full-plate scans, the order of wells and conditions was randomized, and repeated reference readings were used to monitor drift.

To characterize the 24 independent illuminator surfaces, a rectangular 6 × 4 grid with the 19.6 mm well pitch was fitted to the optically located centres of the four corner wells. Most scans were made with the light sensor facing the illuminator surface at a fixed height. In these full-plate scans the sensor face was 4 ± 1 mm above the illuminator surface. A gap of 3 mm was adopted (see Self-consistent radiation model), which places the active die 5.4 mm above the illuminator surface; this is reported as the 5.4 mm detector plane, and irradiances measured there are denoted *E*_5.4_. Three scans were made in this plane: the intensity-level calibration series, the spatial maps and the crosstalk maps.

For the spatial maps, the light sensor rastered a 20 × 20 mm square centred on each well in 2 mm steps (11 × 11 positions) at intensity level 16, with well order randomized with row and column balance. The nominal culture geometry of the 24-well plate gives a culture radius of *R* = 7.75 mm. Quantitative analysis used the innermost 37 sampled positions within *r ≤ r*_drop_, where *r*_drop_ = 6.3 mm is the radius within which the culture-plane irradiance remains above 85% of its centre value (see Results). Within-well spatial variation was calculated as the sample standard deviation divided by the mean of the 37 positions. Each map was then normalized to its own analysis-region mean. Radial profiles were obtained by grouping normalized positions by distance from the fitted well centre; coefficients of variation around circles of radius *r* were calculated within each well at each sampled radius before averaging across wells. Between-well variation in spatially averaged output was calculated from the 24 analysis-region means.

For the crosstalk maps, one well was illuminated at level 16 while the light sensor rastered a neighbouring well with the same 11 × 11 pattern. Maps were acquired in both directions across all 38 side-sharing boundaries, giving 76 measured maps. Fourteen directed diagonal pairs were also selected by stratified sampling of corner, edge and interior receiver wells and were measured at the 37 analysis-region positions. The acquisition order of source conditions was balanced. For each directed pair, crosstalk is the mean dark-corrected receiver signal within *r ≤ r*_drop_ divided by the emitting well’s mean direct signal in the same region.

Two further scan types, each repeated on three wells, informed the radiation model. Spatial maps with the same 11 × 11 pattern were repeated at intensity level 16 with the sensor face 8.6, 15.6 and 25.6 mm above the illuminator surface, heights calibrated by spacer contact. For angular profiles, the light sensor was moved in a plane perpendicular to the illuminator surface along arcs of 40, 55 and 70 mm radius centred on the well, while a servo kept the sensor pointed at the well. Each arc covered ± 65° in 5° steps and was scanned in both directions. The central ± 15° of the 70 mm arc was resampled in 1° steps. The central part of each arc was acquired at intensity level 16 and the wings at level 63, and the two were joined using overlapping angles.

### 3.3 Intensity-level response

The intensity-level series comprised one complete 24-well scan per level, giving one reading for each well and level. Intensity levels 8 and 50 were repeated at separated positions in the sequence, and a central reference well at intensity level 16 was measured before and after the campaign to quantify drift.

For each well *i*, the measured calibration curve *E*_*i*_(*c*) was tabulated against the set intensity level *c*. Departure from proportional response was described by the normalized efficiency, the irradiance per unit of intensity level relative to its value at the reference level,

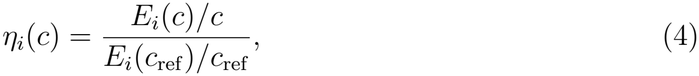

where *c*_ref_ = 16 is the reference intensity level used in most measurements. *η*_*i*_ equals 1 for a response proportional to intensity level; 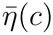 denotes its 24-well mean. Between-well variability at a fixed intensity level was the sample standard deviation divided by the arithmetic mean of the 24 values. Monotonicity was assessed independently for every well.

The measured *E*_*i*_(*c*) values can be used as a look-up table for irradiance targeting. For target *T* and well *i*, the selected level is

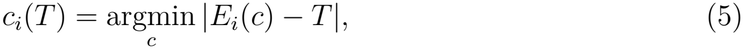

resulting in a target-normalized error

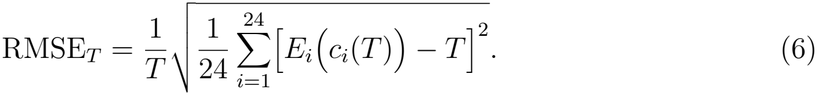

For comparison, a single shared level was chosen for all wells in the same way from the 24-well mean calibration curve, and its error was evaluated with Eq. 6.

### 3.4 Self-consistent radiation model

To characterize the angular and spatial emission properties of the OptoTrain illuminator wells, we sought a rotationally symmetric source description of the average well that reasonably reproduces all measured spatial maps and angular profiles. The emission *L*(*ρ, θ*) at radial position *ρ* on the emitting disc and polar emission angle *θ* was cast in the separable ansatz

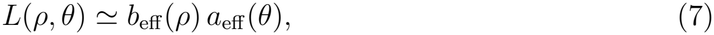

where *b*_eff_(*ρ*) describes the radial surface brightness and *a*_eff_(*θ*) the angular dependence of the emission. For sensor position and orientation *k*, the predicted signal is proportional to

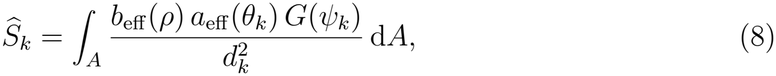

where the integral runs over the illuminator’s emitting disc, *d*_*k*_ is the distance from a source element to the light sensor’s active die, *θ*_*k*_ the emission angle towards the die, *ψ*_*k*_ the angle of incidence at the die, and *G* the light sensor’s angular acceptance (see above). The emitting disc was placed at the top diffuser, i.e. 1 mm (the thickness of the acrylic sheet) below the illuminator surface, with a radius of 8 mm.

The functions *b*_eff_ and *a*_eff_ were determined by fitting Eq. 8 to three data sets described under Characterization scans: *D*_1_, the full-plate spatial maps in the 5.4 mm detector plane; *D*_2_, the maps of three wells at three heights; and *D*_3_, the angular profiles. The maps of *D*_1_ and *D*_2_ were reduced to radial profiles, and the three wells of *D*_2_ and *D*_3_ were given equal weight. The goodness of fit was measured on a logarithmic scale as

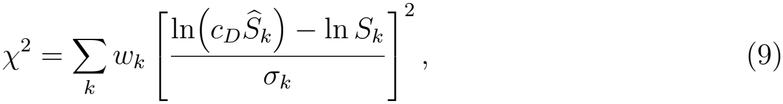

where *c*_*D*_ is a scale factor for the data set *D* containing point *k*, needed because Eq. 8 predicts the signal only up to a constant. For the radial profiles of *D*_1_ and *D*_2_, *w*_*k*_ = 1 and *σ*_*k*_ is the relative standard deviation of the signal at that radius, which includes azimuthal and between-well variation. *D*_1_ was normalized to its own mean, and 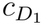 was a free parameter. All maps of *D*_2_ were divided by the same centre reading at the highest plane and shared a single free 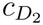, so the fit had to reproduce not only the shape of each radial profile but also the decrease of the signal with height. Each arc of *D*_3_ was normalized to its peak, i.e. 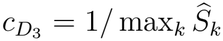 over that arc with *S*_*k*_ likewise peak-normalized; here *σ*_*k*_ was constant and *w*_*k*_ gave each arc equal total weight. The accuracy reported in Results is not *χ*^2^ but a more directly interpretable measure: the unweighted rms of the linear difference *c*_*D*_*Ŝ* _*k*_ *− S*_*k*_ within each data set *D*, expressed as a fraction of the data set’s peak,

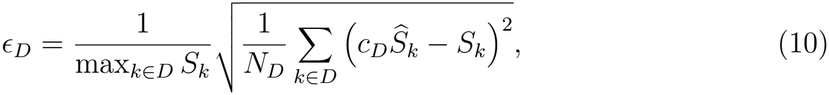

where *N*_*D*_ is the number of points in *D*.

Data sets *D*_1_ and *D*_2_ mainly constrain *b*_eff_ while *D*_3_ constrains *a*_eff_. The two terms were therefore fitted alternately, each minimizing *χ*^2^ (Eq. 9) over its own data set with the other term held fixed. Both terms were represented by smooth curves normalized to unity at *ρ* = 0 and *θ* = 0, and the fit was penalized for departures from a monotonic decrease with radius or angle. The data alone constrain the fine radial structure of *b*_eff_ only weakly: without this penalty, an equally good fit gave a *b*_eff_ that rises again towards the rim, but *r*_drop_ (see Characterization scans) changed by less than 0.1 mm. Each step was solved by bounded nonlinear least squares with the trust-region-reflective algorithm of SciPy (scipy.optimize.least_squares) [Virtanen et al., 2020], with the Jacobian estimated by finite differences. The integral in Eq. 8 was evaluated by Gauss–Legendre quadrature in radius (32 nodes) and uniform sampling in azimuth (96 points). The iteration started from a uniform *b*_eff_ and from *a*_eff_ taken directly from the averaged angular profiles, and stopped when neither curve changed anywhere by more than 0.01%, which took 4 iterations. The detector-face gap of the full-plate scans, known only to within 4 ± 1 mm, was varied from 2 to 5 mm; smaller gaps fitted better but were inconsistent with the scanning setup, so 3 mm was adopted. The result is a source of the form of Eq. 7 that reproduces both types of measurement. Because the angular profiles *D*_3_ determine *a*_eff_, their residuals test self-consistency rather than providing independent validation.

From the fitted source, the half-power angle of the emission was obtained from *a*_eff_(*θ*)*/a*_eff_(0) = 0.5. Irradiance at the cells was calculated from the fitted source for an ideal horizontal cosine receiver, i.e. by replacing the light-sensor acceptance *G*(*ψ*) in Eq. 8 with cos *ψ*:

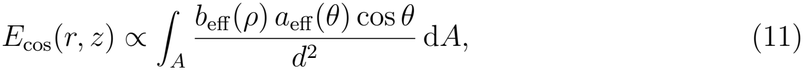

where *d* and *θ* are the distance and emission angle from a source element to a point at distance *r* from the well axis and height *z* above the illuminator surface; for a horizontal receiver the angle of incidence equals *θ*. The culture-plane profile is *E*_cos_(*r*, 1 mm), and profiles at *z* = 0 and 2 mm bound the uncertainty of geometry.

Finally, absolute irradiance at the cells was obtained by scaling the calibrated centre-of-well readings at the detector plane, *E*_5.4_, with a model-derived factor,

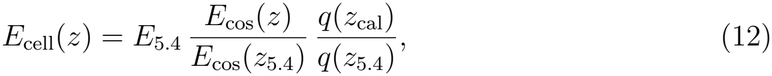

where *E*_cos_(*z*) is the centre value of Eq. 11, *q*(*z*) is the ratio of the sensor-weighted to the cosine-weighted model signal, and *z*_cal_ is the sensor height at calibration (contact). At *z* = 1 mm the factor *E*_cell_*/E*_5.4_ is 1.100 (1.045–1.164 for *z* = 2–0 mm).

### 3.5 Optical timing

Optical timing was recorded from one well at intensity level 16 with a reverse-biased BPW34 photodiode connected to an RP2040 microcontroller ADC and sampled continuously at 100 kSa/s. Continuous rather than triggered acquisition allowed missing, additional and merged pulses to be identified. The drift of the microcontroller clock was verified against NTP time standards.

For each pulse, a local pre-pulse baseline and illuminated plateau were estimated. Turn-on and turn-off times were found by linear interpolation of the 50% crossing between adjacent samples, without smoothing; optical width is the interval between these crossings. Mean transition profiles were obtained by aligning and averaging identical windows around each edge, and 10–90% transition times were calculated from these averages.

Three stimulus sets were recorded. The width series used programmed widths of 1, 2, 3, 5, 10 and 20 ms at a 250 ms onset period, with 1,000 pulses per width. The six condition means were fitted with Eq. 18 by ordinary least squares, while pulse-to-pulse standard deviation was calculated within each condition. The reference test protocol, a Poisson-distributed pattern representative of chronic stimulation of neural cultures, comprised 119 Poisson-distributed, 10 ms wide pulses within a 9.9 s burst followed by 30.0 s without illumination; 25 loops (about 17 minutes) yielded 2,975 pulses.

For the interference test, the 10 ms pulse train was delivered on the measured well while up to 23 other wells ran patterns at intensity level 0 with the same 250 ms period. Their state transitions were placed at the measured pulse onset, at its offset, or halfway between the two edges, and the competing wells were serviced either before or after the measured well in the firmware scan. Each condition contained 200 pulses, and the pattern generator was cleared between conditions.

### 3.6 Thermal characterization

Temperature was recorded once per minute with twelve DS18B20 digital temperature sensors held near the bottom of wells in columns 4–6, at the electronics end of the illuminator, or after the 180° rotation described below in columns 1–3, of a lidded Nunc 24-well plate containing 500 µL water per well. Thus, the primary measured quantity was liquid temperature at the culture plane rather than enclosure temperature. A thirteenth DS18B20 positioned away from the plate provided an ambient reference, and a DHT22 recorded air temperature and relative humidity. The DS18B20 resolution is 1*/*16 °C.

The chronic optical stimulus was the reference test protocol described in the previous section, applied to all 24 wells at intensity level 16; its loop-average duty cycle was *d*_ref_ = 3%. At this level the plate-mean irradiance at the cells, obtained with Eq. 12 at *z* = 1 mm, was 178.6 µW/mm^2^ during a pulse.

The thermal load dataset comprised 14 illuminated conditions acquired both in room-temperature and humidified 37 °C runs. Illuminated-well count (*N*), intensity level (*c*) and duty-cycle fraction (*d*) were varied independently; the conditions included illumination of all 24 wells, of the 12 wells in the two upper rows (A and B), and of the complementary 12 wells in the two lower rows (C and D). Dimensionless relative load was defined as

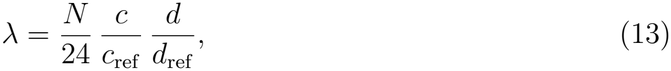

where *N* = 24, *c* = *c*_ref_ and *d* = *d*_ref_ define the unit thermal load, i.e., the load corresponding to the reference test protocol. The 14 tested conditions covered *λ* = 0.5–8, a 16-fold range. Temperature rises were established relative to each sensor’s own dark baseline. The extent of heat diffusion – i.e., the difference between local and diffuse heating – was established by illumination patterns in which only half of the plate was lit: warming in the non-illuminated half represented diffusive heat. A 180° rotation of the whole illumination-unit assembly distinguished temperature gradients within the device from gradients in the incubator.

Heating and cooling were described as the sum of a local and a shared component. The temperature rise of the liquid in well *w* is

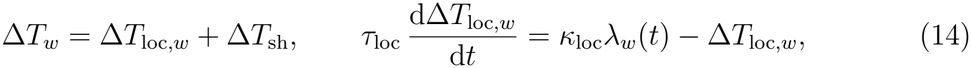

where *λ*_*w*_ = (*c*_*w*_*/c*_ref_)(*d*_*w*_*/d*_ref_) is the relative load of the LED under well *w*, zero for a non-illuminated well. The local component describes heating of each well by its own LED. The shared component describes warming of the whole illumination unit by the total dissipated power, which reaches the wells after a lag; it was modelled as two first-order responses in series,

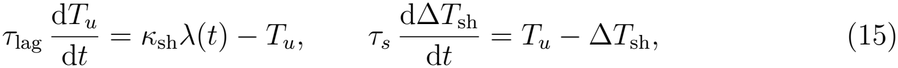

where *λ*(*t*) is the relative load of the plate (Eq. 13) and *T*_*u*_ is an auxiliary variable. With all wells illuminated, every well approaches the plateau rise (*κ*_loc_ + *κ*_sh_)*λ*. The five parameters were fitted jointly to the mean rises of the six sensors in illuminated wells and of the six in non-illuminated wells during the four half-plate conditions of the two 37 °C runs, after the contributions of the other conditions of each run had been removed. The fit gave *τ*_loc_ = 13 min, *τ*_lag_ = 10 min, *τ*_*s*_ = 44 min, *κ*_loc_ = 0.045 °C and *κ*_sh_ = 0.19 °C per unit load. Without further adjustment, the model was then compared with the full-plate conditions of the same runs.

The plateau rise of each of the 14 conditions was obtained from the plate-mean levels at the end of each illuminated period and of the dark periods flanking it, corrected for incomplete settling and for carryover from the preceding conditions with the plate-mean response of Eqs. 14 and 15; for the run interrupted by a 5 h logger outage, this response was fitted to the complete record instead. Plateau rise was fitted against relative load with the proportional model

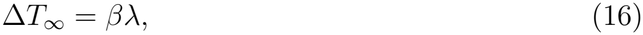

and separate log–log fits tested its dependence on intensity level and duty cycle. Spatial gradients were estimated across rows and columns.

The safe-operating envelope gives the predicted rise of the hottest well above the dark plate mean with all 24 wells active,

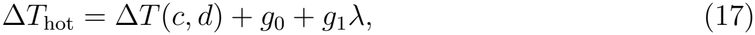

where Δ*T* (*c, d*) = 0.2300 °C (*c/c*_ref_)^0.994^(*d/d*_ref_)^0.967^ is the plate-mean rise from the log–log fits. *g*_0_ = 0.15 °C is the excess of the warmest column over the plate mean with the LEDs off, i.e. half of the temperature difference across the plate. *g*_1_ = 0.097 °C per unit load is a conservative allowance for additional, illumination-driven warming of the warmest column relative to the sensors that measured the plate-mean rise; it was derived from the largest of three independent estimates of the illumination-driven gradient. Deviations of individual wells from a linear column gradient did not exceed the sensor noise and were neglected. Intensity level was converted to plate-mean irradiance at the cells using the optical calibration and Eq. 12, and the duty cycle at which Δ*T*_hot_ reached 2 °C, i.e. 39 °C in a 37 °C incubator, was solved numerically.

### 3.7 Animal handling

For the experiments, CD1 wild-type mice (Charles River Laboratories, Wilmington, MA, USA; organism: RRID: IMSR_CRL:22) were used as cell donors. The animals were housed at 22 ± 1 °C with a 12/12-hour dark/light cycle. Water and food were available ad libitum. Experiments were carried out in accordance with the Hungarian Act of Animal Care and Experimentation (1998, XXVIII) and with Directive 2010/63/EU of the European Parliament and of the Council of 22 September 2010 on the protection of animals used for scientific purposes. Experimental protocols were approved by the Animal Care and Use Committee of Eötvös Loránd University. Sacrificing the animals to obtain brain tissue and prepare primary neuronal cultures was regarded as organ donation. All possible efforts were made to minimize the number of animals used.

### 3.8 Preparation and transduction of primary hippocampal cultures

Primary cultures of embryonic hippocampal neurons were prepared from CD1 mice on embryonic day 17–18. Pregnant animals were sacrificed by cervical dislocation. Embryonic hippocampi were aseptically dissected, and hippocampal tissue was digested and triturated as described previously [Czöndör et al., 2009]. Cells were seeded at 1.2–1.5 × 10^5^ cells per well onto glass coverslips in 24-well plates coated with poly-L-lysine (Sigma-Aldrich, P1524) and laminin (R&D Systems, #3446-005-01) and cultivated at 37 °C in 5% CO_2_ atmosphere. Neurobasal Plus medium containing 2% B-27 Plus supplement, 0.5 mM Glutamax, 5% FCS, 40 µg/mL gentamicin and 2.5 µg/mL amphotericin B (all from Thermo Scientific) was used for plating and for a complete medium change on the first day after plating (DIV 1). To inhibit glial cell division, 10 µM cytosine *β*-D-arabinofuranoside (Sigma-Aldrich) was added to the cultures on DIV 4. On the 5th, 9th and 12th day after plating, one half of the culture medium was replaced with fresh BrainPhys medium (STEMCELL Technologies) supplemented with 2% SM1 (STEMCELL Technologies), 40 µg/mL gentamicin (Sigma-Aldrich) and 2.5 µg/mL amphotericin B (Sigma-Aldrich). Neurons were transduced on DIV 6 with pLenti-EF1a-hChR2(H134R)-EYFP-WPRE (Addgene plasmid #20942; originally generated by Deisseroth Lab, Stanford University) at a multiplicity of infection (MOI) of 10. Transduced neurons were identified by EYFP fluorescence 48 h after transduction. Whole-cell patch-clamp recordings were performed on DIV 15–17.

### 3.9 Electrophysiological recordings

Electrophysiological recordings Patch-clamp recording of channelrhodopsin-expressing neurons requires their visualization through a microscope and patching with a glass microelectrode attached to a micromanipulator. These cannot be performed while the culture is mounted on OptoTrain. We therefore exposed the opsin-expressing cells to 470 nm light through the microscope objective at irradiances within and above the OptoTrain range while recording their electrical responses.

Recordings were made at room temperature in whole-cell configuration on an Axiovert 200M microscope (Zeiss) equipped with an EC Plan-Neofluar 20 × /0.5 objective, using a MultiClamp 700B amplifier (Molecular Devices). Intracellular voltage and current traces were sampled at 20 kHz, and stimulus command waveforms were generated by the data acquisition software DASYLab 2016 (National Instruments). Patch pipettes were pulled from standard-wall glass capillaries of 1.5 mm outer diameter (World Precision Instruments); access resistance was 5-10 MΩ. The bath solution (ACSF) contained 140 mM NaCl, 5 mM KCl, 2 mM CaCl_2_, 1 mM MgCl_2_, 5 mM HEPES and 10 mM D-glucose (pH 7.45), and the pipette solution 100 mM K-gluconate, 10 mM KCl, 20 mM KOH, 2 mM MgCl_2_, 2 mM NaCl, 10 mM HEPES, 0.2 mM EGTA and 5 mM D-glucose (pH 7.3). Illumination was delivered through the objective by a Zeiss Colibri 2 LED system at 470 nm. ChR2-expressing cells were selected by their YFP fluorescence during the measurement, and only ChR2-positive cells were analysed. Synaptic transmission was not blocked pharmacologically.

For photocurrent measurements, cells were voltage-clamped at *−* 60 mV, and 0.2 s light steps were applied at different irradiances. For current-clamp recordings, a holding current between *−* 20 and 0 pA was injected as required to maintain the membrane potential between *−* 60 and *−* 50 mV prior to stimulation. Photocurrent measurements were obtained from six cells, and current-clamp recordings from five cells, originating from three independent cultures. Records were analysed with NeuroExpress (https://www.researchgate.net/publication/323547374). Action currents (fast voltage-dependent Na^+^ currents activating during strong ChR2-mediated photocurrents), occasionally observed, were excluded from the photocurrent analysis; only the underlying light-evoked photocurrent was quantified when determining the amplitudes shown in Fig. 8b.

### 3.10 Photostimulation

Irradiance at the specimen plane was estimated from a calibration with the TSL2591 probe. An independent second estimate was obtained by using the integrating-sphere head PT-9610 sensor and dividing the total power by the area of the illuminated field photographed at the specimen plane (1.2–1.5 mm diameter). For a Colibri setting *c* in percent, *E ≈ k* (*c −* 0.45) with *k* = 366–479 µW/mm^2^ per percent. Irradiances are quoted for the midpoint of this band, *k* = 422 µW/mm^2^ per percent; the width of the band corresponds to ±13% on every value, and that uncertainty applies to all irradiances reported for these recordings.

Two stimulus series were applied, both with light pulses triggered from the acquisition software. Photocurrent was measured under voltage clamp at illuminator settings of 1, 2, 3 and 4%, approximately 230, 650, 1080 and 1500 µW/mm^2^, with one step per setting; photocurrent amplitude was taken as the peak of the smooth inward current, with superimposed action currents excluded. Firing was measured under current clamp with packets of five to seven light pulses of 2 ms delivered at approximately 30 Hz within the packet, the packets repeated at approximately 2 Hz (onset-to-onset interval about 500 ms), at Colibri intensity settings of 1, 2 and 3%, delivering approximately 230, 650 and 1080 µW/mm^2^. Six cells were recorded in voltage clamp and five in current clamp.

## 4 Results

### 4.1 Irradiance adjustable up to 600 µW/mm^2^ at the culture plane

To establish the calibration curve, the mapping from intensity level to irradiance, the light sensor was read at the centre of each well at every intensity level. As Fig. 2a demonstrates, the mean irradiance across the 24 well centres increased from 11.5 µW/mm^2^ at level 1 to 553.4 µW/mm^2^ at level 63. At the maximal level the individual wells ranged from 494.6 to 611.3 µW/mm^2^ with a coefficient of variation of 5.4%.

**Figure 2:**
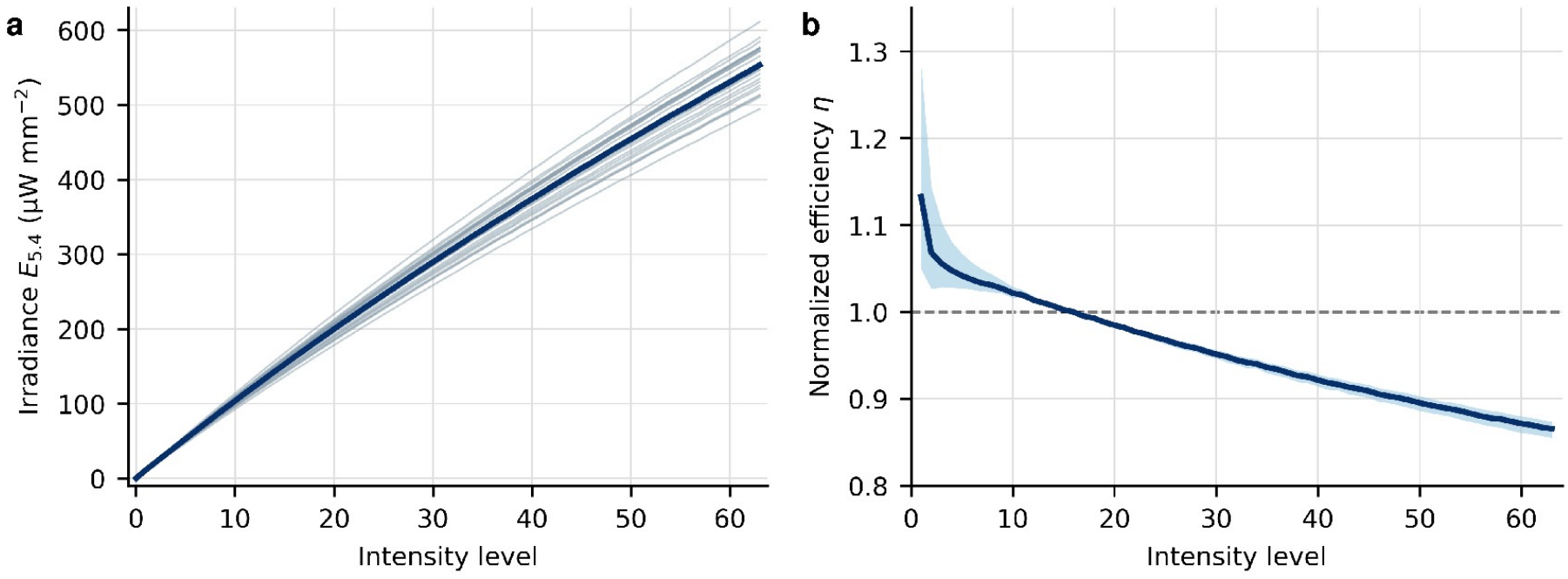
Calibration curves of the 24-well illuminator. (a) Measured irradiance at the 5.4 mm detector plane vs the intensity level for each of the 24 wells (grey) and their arithmetic mean (blue). Each point is one reading at the centre of a well. (b) Normalized efficiency *η*(*c*) (Eq. 4), evaluated for each well and shown as a range (shading) and as the 24-well mean (blue). The proportional response is indicated by the dashed line.

Irradiance increased monotonically with intensity level in each well. The calibration curve was smooth but slightly sub-linear (Fig. 2b): the mean normalized efficiency fell to 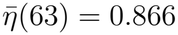. The complete calibration curve of each well can be stored as a lookup table. Drift during acquisition was small: both the plate mean at the repeated levels and a reference well measured at the start and end of the campaign changed by less than 0.25%. Using the self-consistent radiation model (Eq. 12), whose culture-plane profile is presented in the next subsection (Fig. 3), the plate-mean irradiance at the well centre spans approximately 13–609 µW/mm^2^ at the culture plane, 1 mm above the illuminator surface.

**Figure 3:**
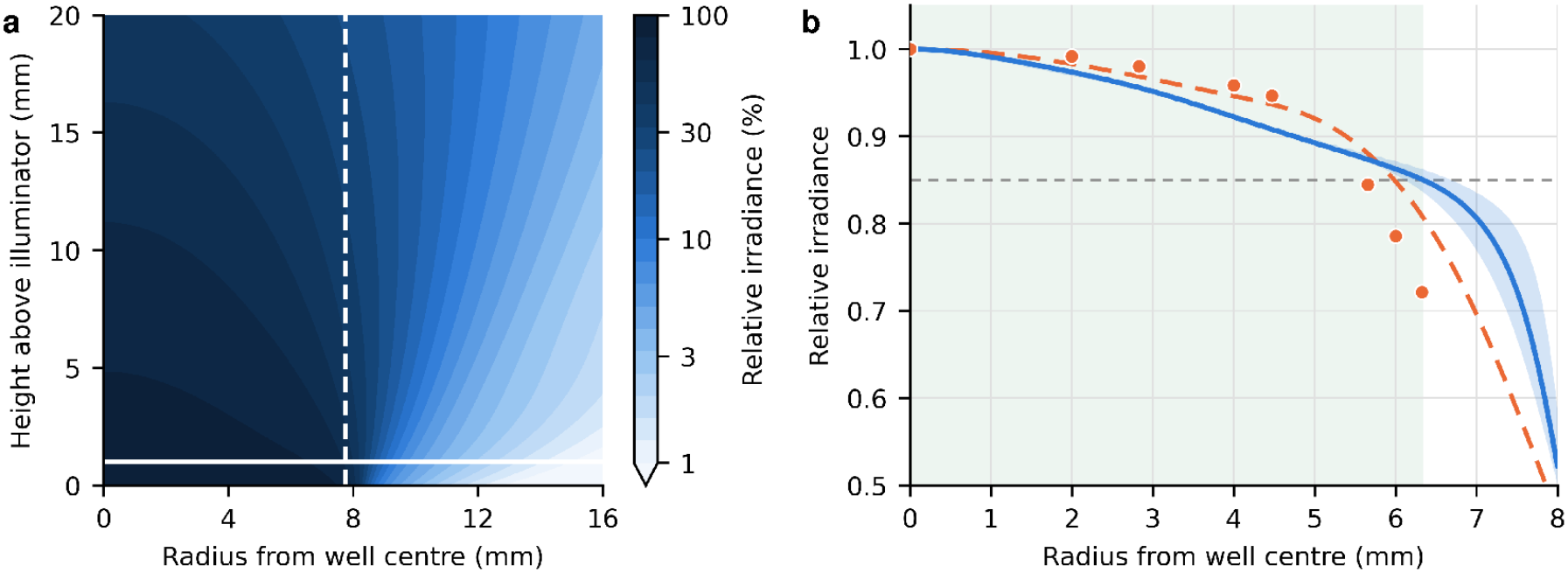
Irradiance across one well. (a) Reconstructed field above the illuminator surface for a cosine receiver (Eq. 11), relative to its maximum; the solid white line marks the culture plane 1 mm above the illuminator surface and the dashed line the culture radius *R* = 7.75 mm. (b) Radial profile at the culture plane, normalized to its centre value. The blue curve represents a culture 1 mm above the illuminator surface and the blue band spans heights of 0–2 mm. The shaded region marks *r ≤ r*_drop_, within which the culture-plane irradiance stays above 85% of its centre value (grey dashed line). Orange points are the 24-well mean measurements at the raised detector plane; the orange dashed line is the reading predicted for that sensor and plane. The sensor collects light over a cone of directions. Near the illuminated edge, part of this field of view includes adjacent non-emitting surface and lowers the reading.

### 4.2 Within-well irradiance is near-uniform except at the well edge

The 2D spatial distribution of irradiance was determined on a 2 mm grid at 5.4 mm detector height above the illuminator surface (drift below 0.15% over the 12 h mapping campaign), while the angular radiation profile was measured along three arcs of various radii, each centred on the well. These data were combined into a self-consistent radiation model (Fig. 3a; Methods) which reproduced the measured values with rms differences less than 5% of the profile maximum (Eq. 10); the largest local deviations, up to about 10% of the centre value, occurred near the well edge. The self-consistent model predicts a half-power radiation angle of approximately 17.4°. The radiation model evaluated at the culture plane, approximately 1 mm above the illuminator surface (Eq. 11), yields the estimated radial irradiance profile (blue curve in Fig. 3b). The model evaluated at the 5.4 mm detector height (Eq. 8; orange dashed line in Fig. 3b) well approximates the measured radial profile (orange data points). The culture-plane field was brightest at the centre and its radial profile decreased monotonically with the radius (Fig. 3b). Irradiance remained above 85% of the centre value out to *r*_drop_ = 6.3 mm, i.e. over two-thirds of the culture area, whereas at the well wall (*r* = 7.75 mm) it was approximately 65%. Within *r ≤ r*_drop_, the model predicts a within-well coefficient of variation of approximately 5% at the culture plane, the main contributor being the radial falloff. Rotational homogeneity was assessed directly at the detector plane, where the measured coefficient of variation around a circle of radius *r* was less than 10% for all *r ≤ r*_drop_.

### 4.3 Between-well variation in spatially averaged irradiance is below 4%

The 2 mm grid maps, obtained for all 24 wells, were also used to compare spatially averaged output of the wells. Irradiance was averaged over the 37 positions within *r ≤ r*_drop_ for each well. At intensity level 16, the between-well coefficient of variation was 3.90% (Fig. 4a). This estimator averages 37 positions per well; the centre-of-well estimator used in Fig. 2 and below rests on a single reading per well from a separate intensity-level series and gives 5.4% at the same level, so the two values are not directly comparable.

**Figure 4:**
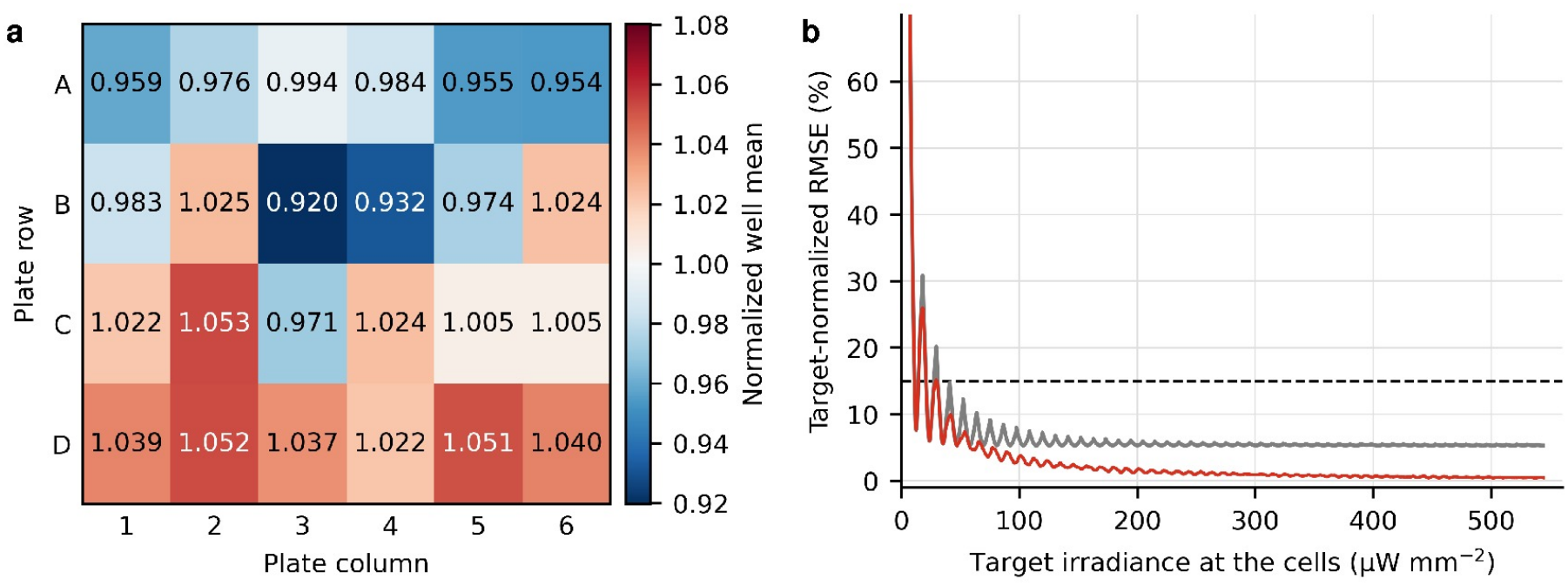
Matching between wells. (a) Mean irradiance within *r ≤ r*_drop_ for each well at intensity level 16, normalized to the plate-wide mean (144.5 µW/mm^2^ at the 5.4 mm detector plane). (b) Target-normalized root-mean-square error (Eq. 6) against the requested irradiance at the cells when all wells share one intensity level (grey) or receive independently selected levels (red); the dashed line marks 15%, the within-well drop at *r*_drop_. Panel b uses centre-of-well calibration curves and excludes within-well spatial variation.

Centre-of-well measurements across the complete intensity-level range were used to predict the effect of per-well calibration. Choosing for each well the integer level whose output lies nearest the requested irradiance (Eq. 5) minimizes the target-normalized root-mean-square error (Eq. 6), and because the shared level is always among the available candidates, the error of the per-well policy can never exceed that of the shared-level policy (Fig. 4b). At a target of 150 µW/mm^2^ at the cells the error fell from 5.61% to 2.01%, and at 300 µW/mm^2^ from 5.32% to 0.88%.

### 4.4 Optical crosstalk to adjacent wells is less than 0.1%

Crosstalk was measured with the same 2 mm grid scans as the spatial maps, except that the scanned well was not the illuminated one: a single well was illuminated at intensity level 16 while the light sensor rastered an adjacent, dark well. Both directions were measured across all 38 side-sharing boundaries of the plate, giving 76 directed measurements. Crosstalk was defined as the mean signal within *r ≤ r*_drop_ of the scanned well, divided by the mean direct signal of the illuminated well over the same region in the spatial maps (Fig. 5a). Side-sharing crosstalk had a median of 0.0415% and a maximum of 0.062%.

**Figure 5:**
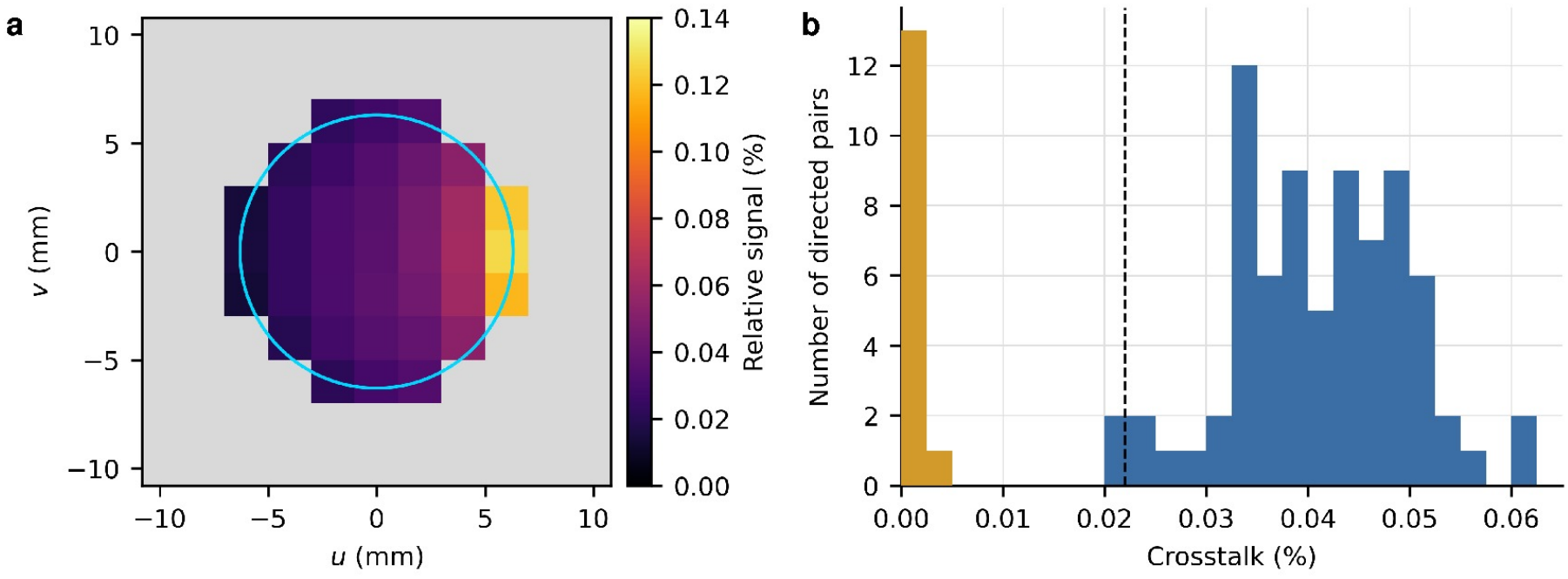
Optical crosstalk between wells. (a) Mean signal within the receiving-well analysis region, *r ≤ r*_drop_, across 76 directed measurements between side-sharing wells. Each map was rotated so that the illuminated well lies to the right; the circle marks *r* = *r*_drop_, and positions outside the analysis region are grey. (b) Distribution of crosstalk for side-sharing (blue, *n* = 76) and diagonal (orange, *n* = 14) neighbours; the dashed line shows the measurement limit for diagonal neighbours.

Crosstalk to diagonal neighbours was below the detection limit. In 14 directed diagonal pairs, measured in the same way at the 37 positions within *r ≤ r*_drop_, the largest value was 0.004%, against a limit of 0.022% corresponding to one detector count at every position (Fig. 5b).

### 4.5 Optical pulse widths are reproducible to a few microseconds

To characterize the delivered light pulses, a photodiode placed over one well recorded its optical output continuously at 100 000 samples/s while the well was driven at intensity level 16 (Methods). Three pulse patterns were applied. First, rectangular pulses of 1–20 ms width were repeated every 250 ms to relate delivered to programmed widths. Second, a reference test protocol of Poisson-distributed 10 ms pulses, representative of chronic stimulation of ChR2-expressing neural cultures, was applied. Third, a 10 ms pulse train was repeated while up to 23 other channels changed state at defined times relative to the reference pulse, to test interference between channels.

Continuous recording allowed missing, additional and merged pulses to be identified. All 11,375 expected pulses were present and distinct across the three datasets: 2,975 in 25 consecutive loops of the reference test protocol, 6,000 in the pulse-width series and 2,400 in the interference series.

The mean optical waveforms were rectangular, without detectable overshoot or settling (Fig. 6a). The 10–90% transition times were 16.2 µs at turn-on and 16.0 µs at turn-off and did not vary with pulse width. Programmed and delivered pulse width were related by

**Figure 6:**
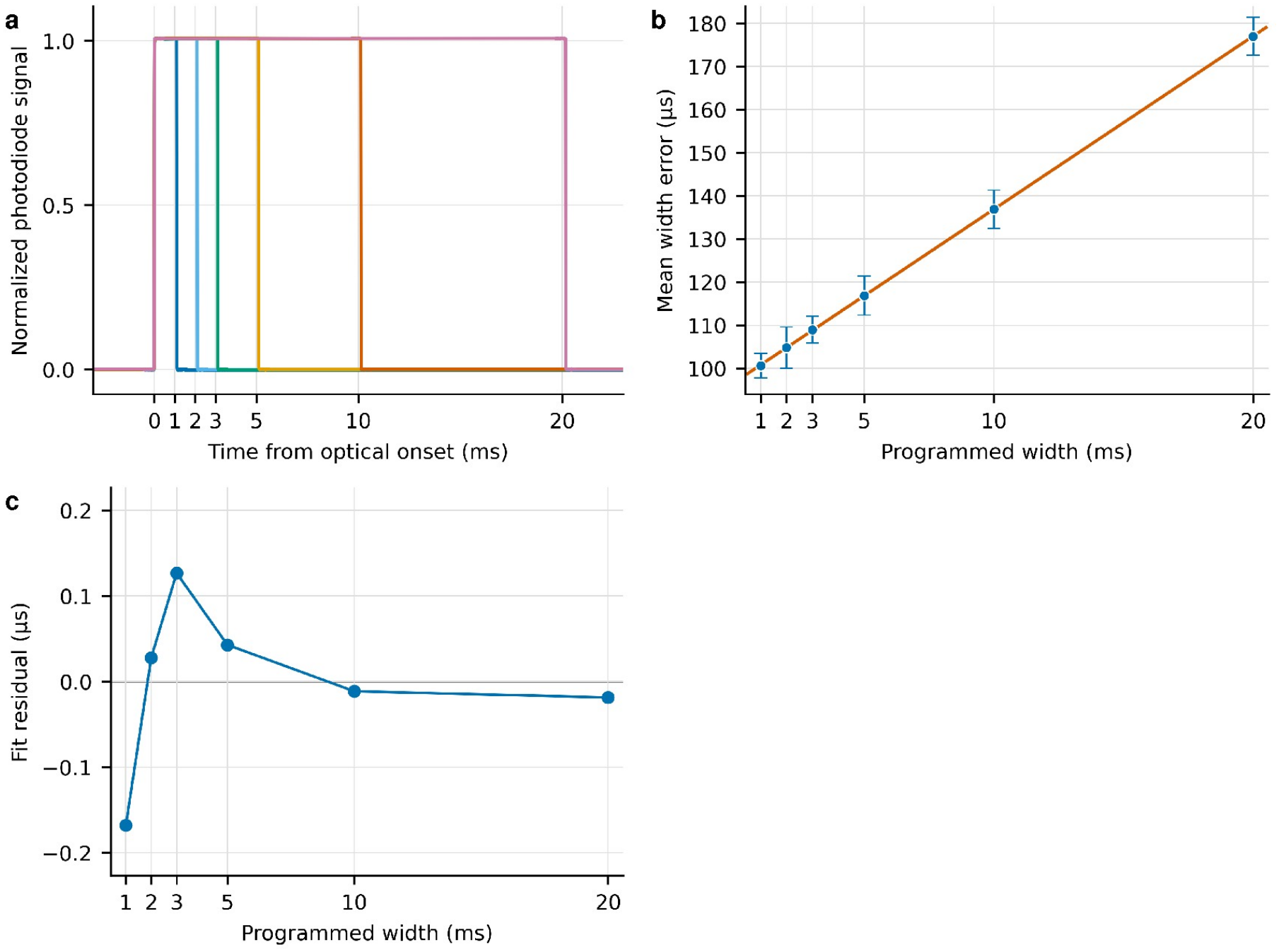
Delivered optical waveform and pulse-width fidelity. (a) Mean normalized waveform at each tested pulse width (1, 2, 3, 5, 10 and 20 ms). (b) Mean width error against programmed width (mean ± SD, *n* = 1,000 pulses per width) with the least-squares fit of Eq. 18. (c) Residuals of the linear calibration.

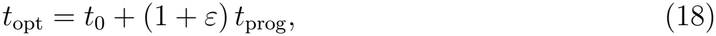

where the fitted intercept was *t*_0_ = 96.8 µs and the slope exceeded unity by *ε* = 0.40%. The residual error of the six condition means was at most 0.17 µs (Fig. 6c), while individual pulse widths had standard deviations of 2.8–4.8 µs. Both coefficients are consistent with the firmware loop described in Methods: *t*_0_ is a fixed latency per record, which ends each state late without shortening the next, and *ε* reflects the overhead of the relative 1 ms sleep. The inverse relation provides a calibration of mean pulse width, although the current pattern format encodes durations in integer milliseconds and cannot apply it directly.

Finally, to test interference between channels, up to 23 additional channels without light output changed state at the onset or offset of the measured 10 ms pulses, or halfway between the two edges. Transitions placed between the edges left pulse widths essentially unaffected: with all 23 channels the standard deviation was 6.7 µs, compared with 4.6 µs for the measured channel alone. Transitions coinciding with a pulse edge extended 1–1.5% of pulses by about one 1 ms pass of the firmware loop. When the competing channels were serviced after the measured one, they also lengthened the mean pulse width by up to about 0.4 ms. Staggering transitions between channels therefore minimizes interference and preserves few-microsecond reproducibility under a full 24-channel load.

### 4.6 Thermal limits of chronic stimulation

The dissipated electrical power, heating the illumination unit, depends on the irradiance target, duty cycle and the number of illuminated wells. Under the reference test protocol (see Methods), each of the 24 wells was driven at intensity level 16 with a loop-average duty cycle of 3%. In a 37 °C humidified incubator, the mean temperature recorded by the 12 immersed sensors rose by 0.24 °C (Fig. 7b).

**Figure 7:**
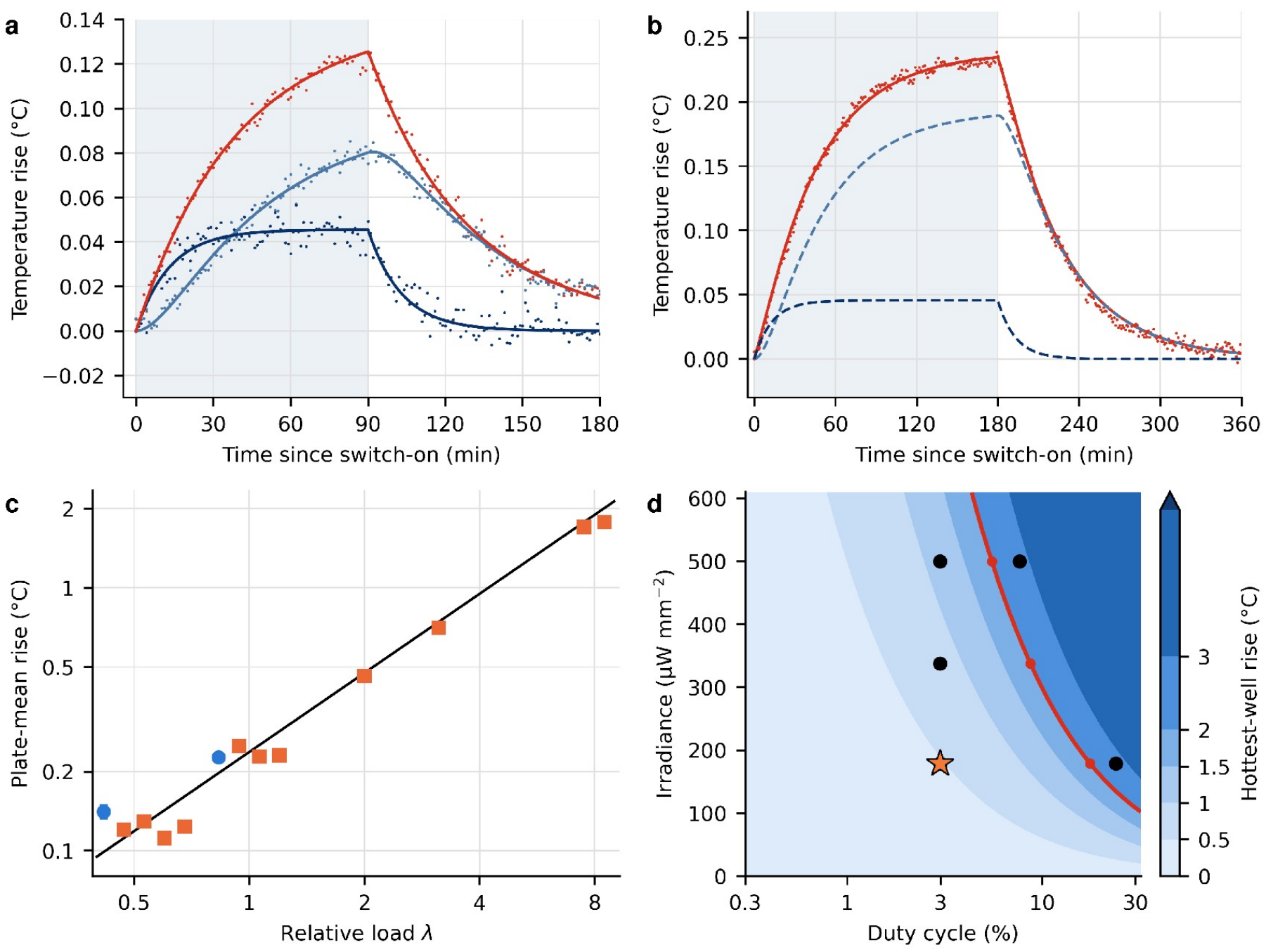
Liquid temperature under prolonged illumination. (a) Half-plate illumination at 37 °C (upper or lower 12 wells lit during the shaded 90 min; mean of four conditions in two runs): rise of the six sensors in illuminated wells (red), of the six in non-illuminated wells (light blue) and their difference (dark blue), each relative to the sensor’s own dark baseline. Lines show the joint fit of Eqs. 14 and 15: the shared component (light blue), the local component (dark blue) and their sum (red). (b) Full-plate illumination at 37 °C (all 24 wells lit during the shaded 180 min; mean of two runs): plate-mean rise of the twelve sensors (dots) and the model prediction with the parameters of (a) (solid line), with its shared and local components (dashed). (c) Plate-mean temperature rise against relative load *λ* (Eq. 13) for 14 conditions spanning *λ* = 0.5–8, at room temperature (blue circles) and at 37 °C (orange squares); the line is the proportional model of Eq. 16. (d) Predicted temperature rise of the hottest well (Eq. 17) against duty cycle and plate-mean irradiance at the cells; the red contour marks the 2 °C operating limit, black dots the measured conditions, the star the reference protocol, and red dots the duty-cycle limits at intensity levels 16, 32 and 50.

Heating had a local and a shared component (Fig. 7a). When half of the wells were illuminated, the liquid in the illuminated wells began to warm immediately, whereas the liquid in the non-illuminated wells began to warm only after a lag of about 10 min. The difference between the two halves, i.e. the heating of each well by its own LED, approached its plateau with a time constant of 13 min and decayed as quickly after switch-off. The shared component, the warming of the whole illumination unit, approached its plateau with *τ*_*s*_ = 44 min (Eq. 15) and made up about two-thirds of the plateau rise of an illuminated well. With the parameters obtained from the half-plate conditions, the model predicted the full-plate response without further adjustment (Fig. 7b); the shared component then contributed about 80% of the rise. Both time constants are much longer than the 40 s stimulus loop, so temperature followed the time-averaged load rather than the placement of individual pulses within a loop.

Fourteen conditions varied illuminated-well count, intensity level and duty cycle over a 16-fold range of relative load, *λ* = 0.5–8 (Eq. 13). Plate-mean plateau rise was proportional to relative load (Eq. 16), with a slope of *β ≈* 0.24 °C per unit load and less than 10% scatter, and was nearly the same at room temperature and at 37 °C (Fig. 7c). No nonlinear component was detected up to a temperature rise of 1.78 °C.

The largest spatial feature was a gradient of 0.061 °C per column (0.30 °C across the plate) already present with the LEDs off, with the electronics-containing end warmest. Rotation of the assembly showed that this gradient followed the device. No additional plate-wide gradient attributable to illumination was resolved. Combining the plate-mean rise with the standby gradient and the other terms of Eq. 17, the hottest well was estimated to be at most approximately 0.5 °C above the dark plate mean under the reference test protocol, compared with the 0.24 °C mean rise across the plate (Fig. 7b).

The safe-operating envelope (Eq. 17) gives the duty cycle at which the predicted rise of the hottest well reaches 2 °C (Fig. 7d). At plate-mean irradiances at the cells of 178.6, 337.5 and 499.8 µW/mm^2^, the corresponding duty-cycle limits were 17.6%, 8.7% and 5.5%. The reference protocol used approximately one-sixth of the available thermal load at its irradiance.

### 4.7 ChR2-expressing neurons respond to temporally patterned 470 nm light

To relate the neuronal response to the irradiance range of OptoTrain, whole-cell patch-clamp recordings were performed on primary hippocampal neurons expressing ChR2-H134R-YFP, identified by their YFP fluorescence. The cells were illuminated at 470 nm through a 20× objective at approximately 230–1500 µW/mm^2^ at the specimen plane. Every YFP-positive cell recorded in voltage clamp responded with an inward photocurrent, and the response grew with irradiance (Fig. 8a). The median photocurrent amplitude increased from approximately 50 pA at 230 µW/mm^2^ to 145 pA at 1080 µW/mm^2^, and changed little between 1080 and 1500 µW/mm^2^, where it reached approximately 160 pA (Fig. 8b; *n* = 6 cells). The aggregate response therefore levelled off above approximately 1 mW/mm^2^. At 230 µW/mm^2^, the median photocurrent was about one third of the value at 1500 µW/mm^2^, indicating that substantial ChR2 activation can be achieved even at relatively low light levels.

**Figure 8:**
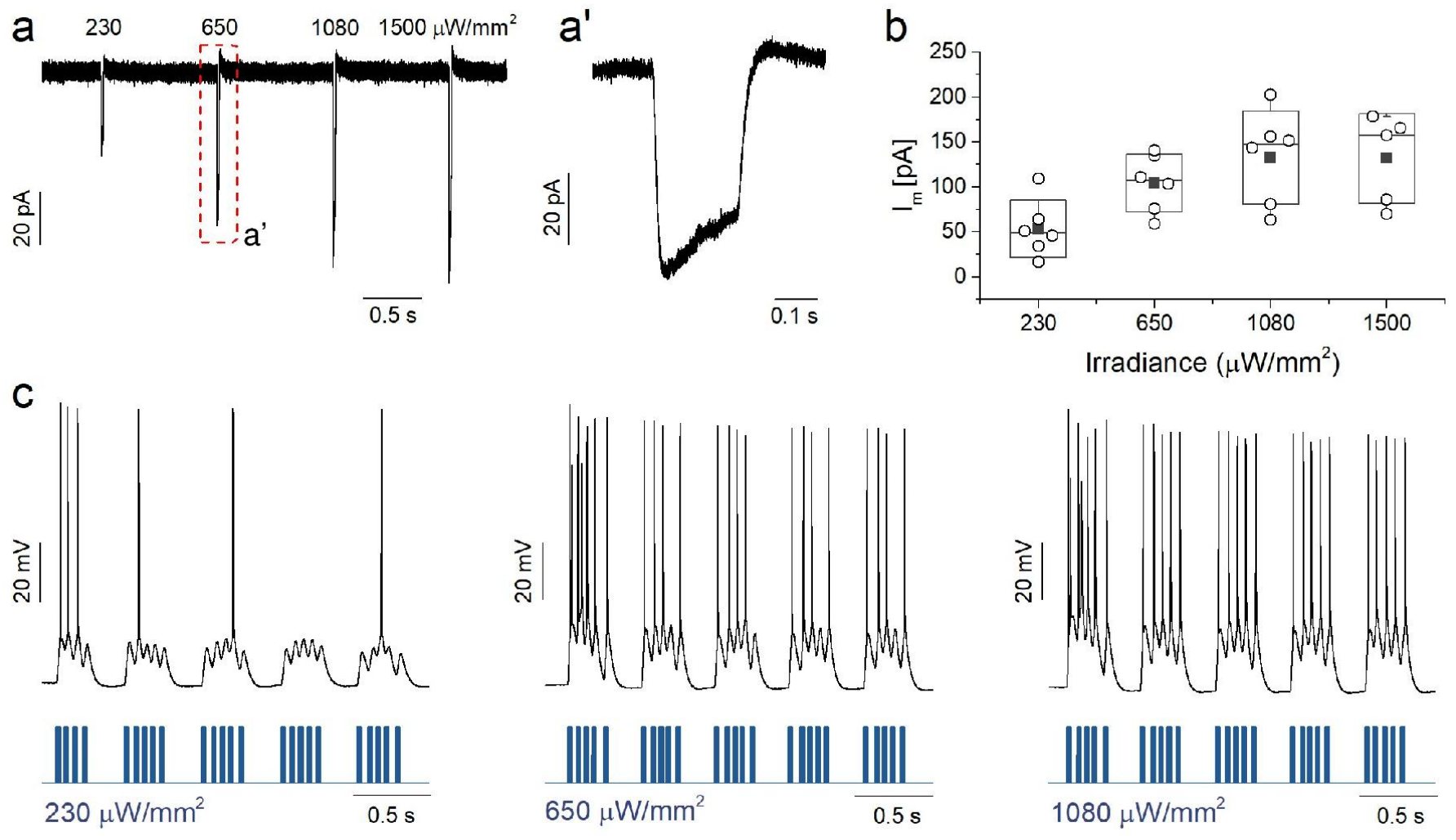
Photocurrent and firing in ChR2-H134R-expressing primary mouse hippocampal neurons. (a) Representative whole-cell photocurrents evoked by 470 nm illumination through the objective at approximately 230, 650, 1080 and 1500 µW/mm^2^. (a^*′*^) Enlarged view of the boxed region in (a). (b) Photocurrent amplitude (*I*_m_) against irradiance (*n* = 6 cells); boxes show the interquartile range with the median (line) and the mean (square), circles are individual cells. (c) Representative current-clamp recordings from the same cell during burst stimulation (packets of five to seven 2 ms light pulses at approximately 30 Hz, packets repeated at approximately 2 Hz) at approximately 230, 650 and 1080 µW/mm^2^ (*n* = 5 cells); blue bars below each trace mark the light pulses. All irradiances carry the ± 13% uncertainty of the microscope calibration.

To assess the functional consequences of ChR2 activation, neurons were recorded in current-clamp mode using a burst stimulation paradigm at various irradiance levels. Pulses were delivered at 30 Hz within packets, and packets were repeated at 2 Hz. At 230 µW/mm^2^, optical burst packets produced mainly subthreshold depolarizations with occasional single action potentials. At approximately 650 µW/mm^2^, all five cells fired trains of action potentials locked to the optical pulse packets, with similar firing patterns at 1080 µW/mm^2^ (Fig. 8c). Thus, 650 µW/mm^2^ was the lowest irradiance tested that elicited bursts in all five cells. The estimated maximum at the OptoTrain well centre (609 µW/mm^2^) falls within the ±13% calibration uncertainty of this microscope measurement.

## 5 Discussion

### 5.1 Design considerations

The processes that motivate chronic stimulation, such as activity-dependent maturation of stem-cell-derived neurons, homeostatic adjustment of synaptic strength, relocation of the axon initial segment, activity-dependent myelination and the maturation of engineered cardiac and muscle tissue, unfold over days to weeks. OptoTrain’s illumination unit resides in a standard cell culture incubator, which suits training protocols that last several weeks: cultures can be started in a staggered fashion, so that plates at different stages of training are maintained in parallel and analysed as they reach the intended stage. The present hardware and firmware connect one illumination unit to each controller, but because each unit executes stored patterns from its own memory, a single controller could in principle serve several illumination units, for example over a shared RS485 bus.

The 24-well format was chosen because neural cultures are often grown on glass coverslips that fit 24-well plates [Ben Mahmoud et al., 2026] and can be transferred individually to patch-clamp recording, immunocytochemistry or imaging after stimulation. The plate itself can also matter: commercial tissue-culture polystyrene surfaces differ in roughness and wettability, cell morphology and proliferation differ among them, and laboratories therefore tend to keep to one manufacturer’s plates [Zeiger et al., 2013]. The 24-well geometry is not standardized; both the well pitch and the contours of the plate are manufacturer-specific. An illumination unit therefore has to be matched to the plates used in a given laboratory, as the unit characterized here was built for the Nunc plate.

### 5.2 Light pulses

Each light pulse delivered by OptoTrain is a single rectangular emission whose amplitude is set by a regulated LED current and whose duration is set by the stored pattern; the measured waveforms had 16 µs transitions and no detectable overshoot at every tested width. Under PWM dimming, the light delivered below full intensity is instead a train of full-amplitude flashes at the modulation frequency, so the effective stimulus depends jointly on the intensity setting, the pulse schedule and the opsin kinetics. With a regulated current the stimulus is specified completely by irradiance, pulse width and timing, which makes training protocols better defined, easier to compare between conditions and easier to reproduce on other equipment. Temporal patterns can be compared at a common irradiance and integrated on-time, and because every well is programmed independently, several paradigms and their controls can share one plate. The cost in electronic complexity is marginal: two integrated 12-channel constant-current drivers serve all 24 wells.

Among the systems in Table 1, the maximum irradiance of approximately 600 µW/mm^2^ at the culture plane is more than an order of magnitude above the reported ranges of optoPlate-96, LAVA and Diya and about twice the estimate for LPA. Only Lumos and the Amuza arrays specify higher values; Lumos is a benchtop system with its own environmental base, which does not lend itself to many staggered plates in one incubator, and the Amuza arrays are controlled as a whole plate or in sectors.

Optical pulse widths were reproducible to a few microseconds. Each record adds a latency of 97 µs, which lengthens a 1 ms pulse by about 10%, so patterns compared at matched dose should share pulse width and record structure; time-critical protocols should also avoid coinciding transitions in different wells, which occur whenever several wells run the same pattern in phase. The simple scheduler implemented in the firmware was considered sufficient for the intended protocols. In a revised scheduler, each channel’s next deadline is counted from the moment its write could start, and due channels are serviced in deadline order. On a driver board of the same design, delivered widths of 1–20 ms then matched the programmed widths to within 4 µs without calibration, and transitions coinciding in up to 11 other channels changed pulse widths by less than 2 µs.

### 5.3 Thermal limits

Heat rather than peak irradiance is likely to set the upper bound for many chronic protocols, as it does for in vivo optogenetics [Stujenske et al., 2015, Owen et al., 2019]. The reference test protocol raised mean liquid temperature by only 0.24 °C, but the proportional thermal model predicts progressively lower allowable duty cycles as irradiance increases: 17.6%, 8.7% and 5.5% at plate-mean irradiances at the cells of approximately 180, 340 and 500 µW/mm^2^. The patterns of the accompanying study [Ben Mahmoud et al., 2026] deliver 60 pulses of 2 ms per minute, a duty cycle of 0.2%, at intensity level 60 in nine wells. This corresponds to a relative load of *λ ≈* 0.09 (Eq. 13), which by Eq. 16 raises the plate-mean temperature by about 0.02 °C. We selected a 2 °C rise (39 °C in a 37 °C incubator) as the operating limit for chronic stimulation. The biological effects of this temperature depend on the culture and exposure duration. Prolonged exposure to 39 °C can alter presynaptic properties in cultured hippocampal neurons even without detectable loss of viability [Feng et al., 2022], and mammalian heat-shock responses have been detected at approximately 39.5–40.5 °C [Lipan et al., 2007]. For high optical loads, lowering the incubator setpoint could maintain the intended steady-state temperature. Such compensation must be verified directly in the culture liquid and can correct only a plate-wide increase, not device-fixed gradients or simultaneous conditions with unequal optical loads. Heat is not the only cost of chronic blue illumination: light-exposed culture media can generate cytotoxic photoproducts, and media formulated to limit this damage have been described [Stockley et al., 2017]. Phototoxicity was outside the scope of this characterization and should be controlled for in chronic experiments, for example with illuminated opsin-negative cultures.

### 5.4 Biological response, applications, and outlook

Under temporally patterned 470 nm illumination through the microscope, ChR2-H134R-expressing hippocampal neurons showed inward photocurrents and action-potential firing. At 230 µW/mm^2^, all six cells recorded in voltage clamp produced photocurrents, while burst stimulation in current clamp evoked mostly subthreshold depolarizations with occasional single spikes. All five cells recorded in current clamp fired bursts at approximately 650 µW/mm^2^, near the upper limit of the estimated OptoTrain irradiance range at the well centre. The model predicts that irradiance at the well edge falls to approximately 65% of the central value. Peripheral cells may therefore be less likely to fire bursts than centrally located cells, particularly if opsin expression is low.

The reported half-maximal irradiance for ChR2-H134R photocurrent is approximately 1 mW/mm^2^ [Lin et al., 2009, Mattis et al., 2011]. However, this value reflects an expression-normalized population parameter rather than a strict activation threshold, and strongly expressing neurons can generate action potentials at substantially lower irradiances. Comparable activation has previously been reported at an irradiance within the OptoTrain range: in primary hippocampal cultures expressing ChR2/H134R, 470 nm light at 0.5 mW/mm^2^ evoked inward currents with 1 ms pulses, action potentials with 1–10 ms pulses, and network activation during chronic stimulation [Lignani et al., 2013]. The present recordings were made in primary hippocampal neurons at DIV 15–17. Immature neurons, such as the NE-4C-derived and iPSC-derived neurons of the accompanying study, have a higher input resistance [Ben Mahmoud et al., 2026], so the same photocurrent depolarizes them more, and the irradiance required for firing in such cultures may be lower than measured here.

OptoTrain is primarily intended for chronic in vitro experiments comparing independently programmed temporal stimulation patterns across parallel cultures. Its 24 individually controlled channels allow multiple stimulation conditions, matched controls, and biological replicates to be included within the same experimental run. Current-regulated intensity control enables optical amplitude to be adjusted independently of pulse timing, without introducing the additional temporal modulation associated with pulse-width modulation. The system is therefore particularly suitable for examining how pulse timing, burst structure, repetition frequency, and cumulative optical exposure influence long-term cellular and network-level responses. Potential applications include studies of activity-dependent neuronal maturation, network development, homeostatic adaptation, synaptic plasticity, and gene expression, as well as parallel optimization of irradiance, pulse duration, burst structure, and inter-stimulation intervals. For fast opsins such as Chronos, current regulation may be particularly useful when a single stimulus lasts about one PWM period. It allows irradiance to be reduced without shortening the light pulse. We tested neuronal responses only with ChR2-H134R, so the effect of pulse shape on firing in Chronos-expressing neurons remains an open question.

In the accompanying study [Ben Mahmoud et al., 2026], OptoTrain was tested extensively and used to deliver oscillatory and Poisson-distributed stimulation patterns matched for pulse number to mouse NE-4C-derived and human iPSC-derived neuronal cultures over 48 h. Despite identical cumulative light exposure, the different temporal patterns produced distinct effects on neuronal maturation, demonstrating the utility of the system for separating the influence of stimulation timing from that of overall optical exposure.

Selection of stimulation parameters should nevertheless be adapted to the biological model and intended endpoint. The electrophysiological measurements provide an indirect functional benchmark because simultaneous patch-clamp recording was incompatible with the geometry of the illumination unit, and the neurons were therefore stimulated using a microscope-based illumination system. Moreover, the reconstructed irradiance was relatively uniform across the central culture region but decreased towards the well wall. Protocols requiring near-maximal irradiance should therefore focus on the calibrated central region or include spatial validation of the biological response. New opsins, cell types, or culture systems should similarly undergo functional calibration before chronic stimulation.

For experiments requiring close matching of illumination conditions, device-specific output verification and well-specific calibration are recommended. The culture-plane irradiance values reconstructed using the finite-source radiation model provide practical estimates of the light available to the cells. Application with a different plate type or format should include verification of mechanical alignment and, where necessary, renewed optical and thermal calibration. Experiments requiring precise temporal coordination across wells should avoid coincident multichannel transitions or deliberately stagger them to minimize interference associated with sequential firmware scheduling.

Long-term protocols should remain within the characterized thermal operating range and preferably avoid sustained operation at the maximum output. Dark controls and illuminated opsin-negative controls matched for irradiance, pulse structure, and cumulative exposure are recommended to distinguish opsin-mediated responses from thermal or blue-light-associated effects. Optical output, culture temperature, cell viability, and relevant stress-sensitive endpoints should be verified when introducing a new culture system, medium, opsin, or stimulation paradigm. Reproducibility can be further supported by reporting the device and firmware versions, plate type, well-specific intensity settings, optical calibration, pulse structure, and cumulative illumination, and by archiving the stimulation files with the corresponding experimental data.

Future developments could extend the platform to additional wavelength ranges, including amber-light modules suitable for inhibitory optogenetic actuators, and to illumination units optimized for alternative culture formats. Each configuration would require dedicated optical and thermal characterization. With appropriate biological calibration and experimental controls, OptoTrain provides a versatile platform for systematic, parallel comparison of chronic optogenetic stimulation paradigms under controlled optical and thermal conditions.

## 6 Data and design availability

The irradiance calibration, spatial and angular radiation-profile data, crosstalk measurements, optical-timing recordings, thermal measurements and electrophysiology data underlying this study will be deposited as supplementary data or in a persistent public repository. The deposited analysis code will include the preparation of the model input data, self-consistent finite-disc reconstruction and generation of the reported optical and thermal results. The OptoTrain hardware, firmware and controller software are proprietary. Instruments are available from the authors on a commercial basis.

## 7 Ethics statement

The animal procedures used to prepare primary hippocampal cultures from CD1 mouse embryos were carried out in accordance with the Hungarian Act of Animal Care and Experimentation (1998, XXVIII) and with Directive 2010/63/EU of the European Parliament and of the Council of 22 September 2010 on the protection of animals used for scientific purposes, and were approved by the Animal Care and Use Committee of Eötvös Loránd University.

## 9 Acknowledgements

The authors gratefully acknowledge Jerome Mertens (formerly University of Innsbruck, Austria) for providing the viral constructs, and Karolina Pircs (HCEMM, Semmelweis University, Budapest, Hungary) for providing access to the BSL-2 laboratory facilities and assistance with viral transduction.

This research was supported by Gedeon Richter Plc. (Budapest, Hungary) through grant KK/364/2020 awarded to K.T., and by the National Research, Development and Innovation Office (grant ANN_135291 awarded to A.Sz.). E.G. was supported by the KDP-2023 funding scheme (project no. C2281060), financed by the National Research, Development and Innovation Fund with support from the Ministry of Culture and Innovation of Hungary.

## References

Maissa Ben Mahmoud, Attila Szűcs, Krisztina Bauer, Anikó Rátkai, Norbert Bencsik, Karolina Pircs, András Czirók, Júlia Tárnoki-Zách, Katalin Schlett, and Krisztián Tárnok. Instructive activity patterns tune intrinsic properties of developing neurons. bioRxiv, 2026. Preprint; DOI to be added.

Edward S Boyden, Feng Zhang, Ernst Bamberg, Georg Nagel, and Karl Deisseroth. Millisecond-timescale, genetically targeted optical control of neural activity. Nat Neurosci, 8(9):1263–8, 2005. doi: 10.1038/nn1525.

Lukasz J Bugaj and Wendell A Lim. High-throughput multicolor optogenetics in microwell plates. Nat Protoc, 14(7):2205–2228, 2019. doi: 10.1038/s41596-019-0178-y.

Katalin Czöndör, Kornelia Ellwanger, Yannick F Fuchs, Sylke Lutz, Márton Gulyás, Isabelle M Mansuy, Angelika Hausser, Klaus Pfizenmaier, and Katalin Schlett. Protein kinase D controls the integrity of Golgi apparatus and the maintenance of dendritic arborization in hippocampal neurons. Mol Biol Cell, 20(7):2108–20, 2009. doi: 10.1091/mbc.e08-09-0957.

Marc Dwenger, William J Kowalski, Hidetoshi Masumoto, Takeichiro Nakane, and Bradley B Keller. Chronic Optogenetic Pacing of Human-Induced Pluripotent Stem Cell-Derived Engineered Cardiac Tissues. Methods Mol Biol, 2191:151–169, 2021. doi: 10.1007/978-1-0716-0830-2_10.

Valentina Emiliani, Emilia Entcheva, Rainer Hedrich, Peter Hegemann, Kai R Konrad, Christian Lüscher, Mathias Mahn, Zhuo-Hua Pan, Ruth R Sims, Johannes Vierock, and Ofer Yizhar. Optogenetics for light control of biological systems. Nat Rev Methods Primers, 2, 2022. doi: 10.1038/s43586-022-00136-4.

Zhendong Feng, Lopamudra Saha, Clio Dritsa, Qi Wan, and Oleg O Glebov. Temperature-dependent structural plasticity of hippocampal synapses. Front Cell Neurosci, 16: 1009970, 2022. doi: 10.3389/fncel.2022.1009970.

Karl P Gerhardt, Evan J Olson, Sebastian M Castillo-Hair, Lucas A Hartsough, Brian P Landry, Felix Ekness, Rayka Yokoo, Eric J Gomez, Prabha Ramakrishnan, Junghae Suh, David F Savage, and Jeffrey J Tabor. An open-hardware platform for optogenetics and photobiology. Sci Rep, 6:35363, 2016. doi: 10.1038/srep35363.

Anubhuti Goel and Dean V Buonomano. Temporal Interval Learning in Cortical Cultures Is Encoded in Intrinsic Network Dynamics. Neuron, 91(2):320–7, 2016. doi: 10.1016/j.neuron.2016.05.042.

Carleton P Goold and Roger A Nicoll. Single-cell optogenetic excitation drives homeostatic synaptic depression. Neuron, 68(3):512–28, 2010. doi: 10.1016/j.neuron.2010.09.020.

Matthew S Grubb and Juan Burrone. Activity-dependent relocation of the axon initial segment fine-tunes neuronal excitability. Nature, 465(7301):1070–4, 2010. doi: 10.1038/nature09160.

Daniel Keppeler, Ricardo Martins Merino, David Lopez de la Morena, Burak Bali, Antoine Tarquin Huet, Anna Gehrt, Christian Wrobel, Swati Subramanian, Tobias Dombrowski, Fred Wolf, Vladan Rankovic, Andreas Neef, and Tobias Moser. Ultrafast optogenetic stimulation of the auditory pathway by targeting-optimized Chronos. EMBO J, 37(24), 2018. doi: 10.15252/embj.201899649.

Nathan C Klapoetke, Yasunobu Murata, Sung Soo Kim, Stefan R Pulver, Amanda Birdsey-Benson, Yong Ku Cho, Tania K Morimoto, Amy S Chuong, Eric J Carpenter, Zhijian Tian, Jun Wang, Yinlong Xie, Zhixiang Yan, Yong Zhang, Brian Y Chow, Barbara Surek, Michael Melkonian, Vivek Jayaraman, Martha Constantine-Paton, Gane Ka-Shu Wong, and Edward S Boyden. Independent optical excitation of distinct neural populations. Nat Methods, 11(3):338–46, 2014. doi: 10.1038/nmeth.2836.

Sant Kumar, Stanislav Anastassov, Stephanie K Aoki, Johannes Falkenstein, Ching-Hsiang Chang, Timothy Frei, Peter Buchmann, Paul Argast, and Mustafa Khammash. Diya - A universal light illumination platform for multiwell plate cultures. iScience, 26(10): 107862, 2023. doi: 10.1016/j.isci.2023.107862.

Hae Ung Lee, Sudip Nag, Agata Blasiak, Yan Jin, Nitish Thakor, and In Hong Yang. Subcellular Optogenetic Stimulation for Activity-Dependent Myelination of Axons in a Novel Microfluidic Compartmentalized Platform. ACS Chem Neurosci, 7(10):1317–1324, 2016. doi: 10.1021/acschemneuro.6b00157.

Gabriele Lignani, Enrico Ferrea, Francesco Difato, Jessica Amarù, Eleonora Ferroni, Eleonora Lugarà, Stefano Espinoza, Raul R Gainetdinov, Pietro Baldelli, and Fabio Benfenati. Long-term optical stimulation of channelrhodopsin-expressing neurons to study network plasticity. Front Mol Neurosci, 6:22, 2013. doi: 10.3389/fnmol.2013.00022.

John Y Lin, Michael Z Lin, Paul Steinbach, and Roger Y Tsien. Characterization of engineered channelrhodopsin variants with improved properties and kinetics. Biophys J, 96(5):1803–14, 2009. doi: 10.1016/j.bpj.2008.11.034.

Ovidiu Lipan, Jean-Marc Navenot, Zixuan Wang, Lei Huang, and Stephen C Peiper. Heat shock response in CHO mammalian cells is controlled by a nonlinear stochastic process. PLoS Comput Biol, 3(10):1859–70, 2007. doi: 10.1371/journal.pcbi.0030187.

Joanna Mattis, Kay M Tye, Emily A Ferenczi, Charu Ramakrishnan, Daniel J O’Shea, Rohit Prakash, Lisa A Gunaydin, Minsuk Hyun, Lief E Fenno, Viviana Gradinaru, Ofer Yizhar, and Karl Deisseroth. Principles for applying optogenetic tools derived from direct comparative analysis of microbial opsins. Nat Methods, 9(2):159–72, 2011. doi: 10.1038/nmeth.1808.

Scott F Owen, Max H Liu, and Anatol C Kreitzer. Thermal constraints on in vivo optogenetic manipulations. Nat Neurosci, 22(7):1061–1065, 2019. doi: 10.1038/s41593-019-0422-3.

Gelson J Pagan-Diaz, Jenny Drnevich, Karla P Ramos-Cruz, Richard Sam, Parijat Sengupta, and Rashid Bashir. Modulating electrophysiology of motor neural networks via optogenetic stimulation during neurogenesis and synaptogenesis. Sci Rep, 10(1): 12460, 2020. doi: 10.1038/s41598-020-68988-y.

Ritu Raman, Caroline Cvetkovic, Sebastien G M Uzel, Randall J Platt, Parijat Sengupta, Roger D Kamm, and Rashid Bashir. Optogenetic skeletal muscle-powered adaptive biological machines. Proc Natl Acad Sci U S A, 113(13):3497–502, 2016. doi: 10.1073/pnas.1516139113.

Nicole A Repina, Thomas McClave, Hunter J Johnson, Xiaoping Bao, Ravi S Kane, and David V Schaffer. Engineered Illumination Devices for Optogenetic Control of Cellular Signaling Dynamics. Cell Rep, 31(10):107737, 2020. doi: 10.1016/j.celrep.2020.107737.

John H Stockley, Kimberley Evans, Moritz Matthey, Katrin Volbracht, Sylvia Agathou, Jana Mukanowa, Juan Burrone, and Ragnhildur T Káradóttir. Surpassing light-induced cell damage in vitro with novel cell culture media. Sci Rep, 7(1):849, 2017. doi: 10.1038/s41598-017-00829-x.

Joseph M Stujenske, Timothy Spellman, and Joshua A Gordon. Modeling the Spatiotemporal Dynamics of Light and Heat Propagation for In Vivo Optogenetics. Cell Rep, 12 (3):525–34, 2015. doi: 10.1016/j.celrep.2015.06.036.

Humsa S Venkatesh, Tessa B Johung, Viola Caretti, Alyssa Noll, Yujie Tang, Surya Nagaraja, Erin M Gibson, Christopher W Mount, Jai Polepalli, Siddhartha S Mitra, Pamelyn J Woo, Robert C Malenka, Hannes Vogel, Markus Bredel, Parag Mallick, and Michelle Monje. Neuronal Activity Promotes Glioma Growth through Neuroligin-3 Secretion. Cell, 161(4):803–16, 2015. doi: 10.1016/j.cell.2015.04.012.

Pauli Virtanen, Ralf Gommers, Travis E Oliphant, Matt Haberland, Tyler Reddy, David Cournapeau, Evgeni Burovski, Pearu Peterson, Warren Weckesser, Jonathan Bright, Stéfan J van der Walt, Matthew Brett, Joshua Wilson, K Jarrod Millman, Nikolay Mayorov, Andrew R J Nelson, Eric Jones, Robert Kern, Eric Larson, C J Carey, Ilhan Polat, Yu Feng, Eric W Moore, Jake VanderPlas, Denis Laxalde, Josef Perktold, Robert Cimrman, Ian Henriksen, E A Quintero, Charles R Harris, Anne M Archibald, Antônio H Ribeiro, Fabian Pedregosa, and Paul van Mulbregt and. SciPy 1.0: fundamental algorithms for scientific computing in Python. Nat Methods, 17(3):261–272, 2020. doi: 10.1038/s41592-019-0686-2.

Ofer Yizhar, Lief E Fenno, Thomas J Davidson, Murtaza Mogri, and Karl Deisseroth. Optogenetics in neural systems. Neuron, 71(1):9–34, 2011. doi: 10.1016/j.neuron.2011.06.004.

Adam S Zeiger, Benjamin Hinton, and Krystyn J Van Vliet. Why the dish makes a difference: quantitative comparison of polystyrene culture surfaces. Acta Biomater, 9 (7):7354–61, 2013. doi: 10.1016/j.actbio.2013.02.035.

